# Sparse Perturbation-guided Inference for Dynamic Reconstruction of Cyclic Regulatory Networks from Single-Cell Data

**DOI:** 10.64898/2026.11.25.769320

**Authors:** Haonan Lu, Xinsen Zhou, Hao Li, Yuezhu Wang, Chaoyi Yin, Yinuo Liu, Leiliang Fan, Libo Zhai, Yonghe Zhao, Xiaoqiang Sun, Xiaoyue Feng, Huiyan Sun

## Abstract

Perturbation experiments provide direct causal evidence for reconstructing gene regulatory networks from single-cell data, but their limited coverage typically spans only a fraction of the regulatory system, constraining large-scale cyclic network reconstruction. Here we develop SPIDER (Sparse Perturbation–guided Inference for Dynamic Reconstruction), a computational framework that addresses sparse global perturbation coverage through topology-guided local-to-global causal inference. SPIDER leverages regulatory structures learned from unperturbed cells to define locally identifiable causal spaces, where concentrated perturbation evidence supports reliable inference and complementary nonlinear and stochastic dynamical models resolve cyclic regulatory relationships. The resulting local causal graphs are progressively integrated into larger global regulatory networks. Across synthetic and diverse biological perturbation datasets, SPIDER improves cyclic network reconstruction, recovers regulatory architectures substantially beyond direct perturbation coverage, reveals disease- and context-specific feedback programs associated with cellular state transitions, and supports in silico prediction of withheld perturbation responses. SPIDER provides a general strategy for reconstructing large-scale cyclic regulatory architectures from sparse perturbational evidence.

## Introduction

Reconstructing biological regulatory networks is fundamental for understanding the molecular interactions that govern cellular responses, state transitions, and disease processes^1^. Beyond mechanistic insights, causal regulatory maps provide a foundation for predictive cellular models, including virtual cells for simulating perturbation responses. Because these regulatory relationships represent directional influences among biological components, resolving their causal structure is essential for elucidating underlying mechanisms. However, observational measurements alone are insufficient for establishing causality, as molecular associations can arise from indirect regulation, shared upstream factors, or other sources of confounding^2^. Perturbation experiments, including genetic and pharmacological interventions, therefore provide a direct strategy for interrogating causal relationships in biological systems^3^. Recent advances in perturbation screening technologies have enabled the profiling of thousands of genetic perturbations across millions of cells; however, perturbational coverage remains highly incomplete in specific biological contexts or cell types^4–6^.

This incomplete perturbation coverage represents a fundamental barrier to causal regulatory network reconstruction. Because most regulatory components remain unperturbed, causal relationships involving unobserved variables cannot be directly resolved, limiting the identifiability of network structures and regulatory directions^7,8^. Moreover, sparse interventions provide limited statistical power for detecting weak causal effects, whereas incomplete measurements increase the likelihood of spurious associations. As a result, models relying on restricted perturbation information often recover only partial regulatory architectures rather than comprehensive causal networks. Consistent with this limitation, recent benchmarking studies of single-cell perturbation response prediction have demonstrated that model performance decreases substantially as perturbation coverage becomes increasingly sparse^9,10^. Developing approaches capable of extracting causal information from sparse perturbations is therefore critical for reconstructing large-scale regulatory networks and understanding the mechanisms underlying cellular decision-making and disease progression.

Beyond incomplete perturbation coverage, the intrinsic cyclic nature of biological regulation presents an additional challenge for causal network reconstruction. Feedback loops are pervasive across biological systems, where negative feedback maintains homeostasis and robustness, whereas positive feedback can drive irreversible cellular transitions such as differentiation and oncogenic transformation^11^. Consequently, predictive models of biological regulation must capture cyclic interactions that shape system dynamics, stability, and state transitions. However, many existing causal discovery approaches assume that the underlying causal graph is acyclic, an assumption that is frequently violated in biological regulatory networks containing feedback structures^12,13^. Recent efforts have therefore focused on developing causal discovery approaches capable of modeling cyclic regulatory systems. LLC infers cyclic structures by analyzing covariance changes induced by interventions, but relies on discrete-time linear assumptions that are inconsistent with nonlinear biological regulation and requires dense, high-quality intervention data^14^. NODAGS-Flow extends structural equation modeling with normalizing flows to infer nonlinear cyclic causal graphs from steady-state observations^15^, whereas Bicycle incorporates stochastic dynamical modeling in latent space to improve the biological realism of cyclic causal inference^16^. Despite these advances, existing approaches remain computationally demanding and are typically restricted to networks containing only small-scale nodes. More importantly, their reliable reconstruction of cyclic structures still depends on extensive perturbation coverage, leaving the challenge of causal inference under sparse interventions unresolved.

To address these challenges, we develop SPIDER (Sparse Perturbation-guided Inference for Dynamic Reconstruction of Cyclic Regulatory Networks), a causal inference framework that exploits intrinsic regulatory structures encoded in unperturbed cells to transform sparse perturbation evidence into reliable local causal discovery and scalable reconstruction of cyclic regulatory architectures. The central principle of SPIDER is to overcome the limited identifiability of sparse perturbation inference by leveraging the regulatory backbone learned from unperturbed cells to define informative local causal inference spaces and guide progressive network expansion. SPIDER first establishes a causal structural skeleton from observational data, which constrains the search space and identifies topology-informed regulatory neighborhoods surrounding perturbed genes. Within these locally resolvable spaces, SPIDER performs cyclic causal discovery by integrating complementary dynamical systems-based and nonlinear causal models to infer robust regulatory relationships while capturing feedback and complex dependencies. Multiple local causal subgraphs are subsequently integrated through ensemble consensus and global calibration to reconstruct coherent global regulatory architectures. This local-to-global causal reconstruction strategy enables reliable inference under sparse perturbation conditions and extends causal discovery beyond directly perturbed genes. Through comprehensive evaluations across simulated and diverse biological perturbation datasets with varying network sizes and perturbation coverages, we demonstrate that SPIDER consistently outperforms existing causal discovery approaches in reconstructing cyclic causal graphs across multiple evaluation metrics. Across biological systems including mouse bone marrow-derived dendritic cells, human brain developmental Perturb-seq data, type 2 diabetes (T2D) pancreatic islet cells, melanoma cells under different treatment conditions, and human embryonic stem cells, SPIDER accurately reconstructs regulatory architectures and identifies key feedback modules associated with cellular states and state transitions. Furthermore, SPIDER provides mechanistic interpretations for both observed and previously untested perturbation effects, highlighting its ability to extract causal regulatory information. By enabling large-scale causal modeling of dynamic regulatory systems, SPIDER provides a foundation for gene function discovery, therapeutic target identification, and predictive cellular modeling.

## Results

### The overall architecture of SPIDER

SPIDER is a causal network reconstruction framework designed to infer cyclic regulatory relationships from sparse perturbation experiments combined with matched unperturbed single-cell RNA-sequencing data(Fig. 1a). The key idea of SPIDER is to integrate static regulatory structures learned from cellular states with dynamic perturbation responses, thereby transforming an underdetermined global causal inference problem into a series of locally identifiable reconstruction tasks. Here, ’dynamic’ reflects two complementary aspects of the framework: the dynamic response of cellular systems following perturbation and the progressive expansion of causal knowledge from local regulatory structures toward global network architectures. SPIDER comprises three coordinated phases: anchoring and search-space construction (Phase I); local cyclic causal inference (Phase II); and network aggregation (Phase III) (Fig. 1b).

**Fig. 1.**
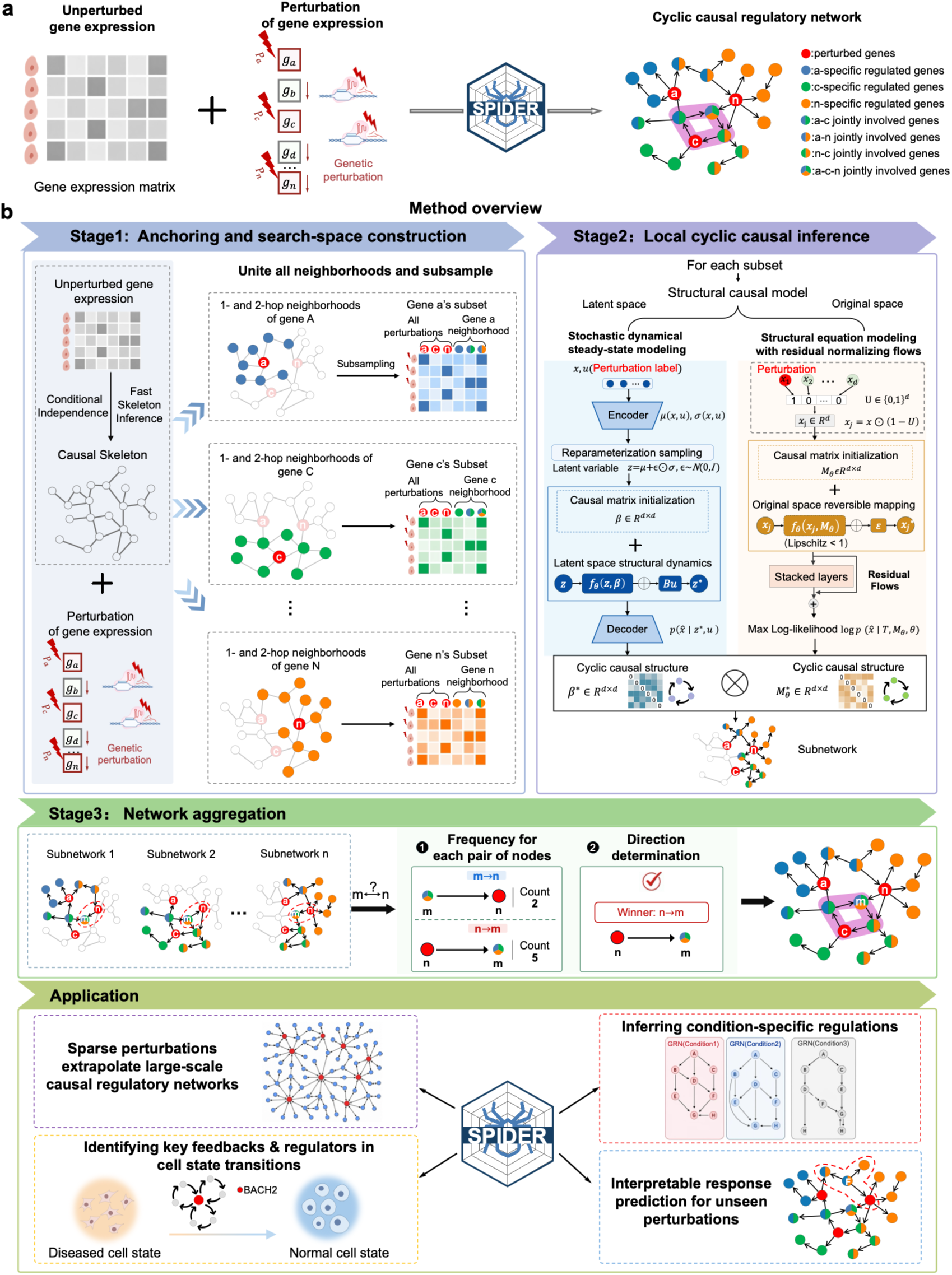
Overview of SPIDER. **a**, Inputs and output. SPIDER uses matched unperturbed profiles, perturbation-specific profiles, and perturbation labels to estimate a directed regulatory graph that permits cycles. Node colours distinguish perturbed, specifically regulated, and jointly involved genes. **b**, **Phase I**: an undirected conditional-dependence skeleton is estimated from unperturbed cells, and first- and second-order neighborhoods around perturbation anchors are sampled to form overlapping local tasks. **Phase II**: a contractive nonlinear fixed-point model and an Ornstein-Uhlenbeck steady-state model independently estimate directed local graphs. **Phase III**: edge support is combined within each task and aggregated across tasks; opposing directions are resolved using the normalized support defined in Methods. The lower panel lists the downstream analyses performed in this study.

In Phase I (anchoring and search-space construction), SPIDER learns a causal structural skeleton from unperturbed single-cell profiles to provide a topology-informed prior for subsequent causal inference. Rather than attempting to infer a genome-scale network directly from sparse perturbations, SPIDER uses this skeleton to identify informative regulatory neighborhoods surrounding perturbed genes and constrain the causal search space. Candidate response factors are obtained by exploring local neighborhoods of perturbed genes within the skeleton, and multiple subsets are generated through cross-sampling to balance perturbation information with inference complexity. This strategy enables reliable local causal reconstruction by maintaining sufficient intervention coverage within each inference task while avoiding the combinatorial complexity of global causal discovery.

In Phase II (local cyclic causal inference), SPIDER reconstructs causal subgraphs within each topology-guided local neighborhood by integrating complementary causal modeling strategies. One strategy leverages stochastic dynamical systems to characterize perturbation-induced responses and directly relate causal interactions to equilibrium properties of the system. The other combines structural equation modeling (SEM) with normalizing flows to capture nonlinear regulatory dependencies while maintaining stable optimization. Together, these complementary approaches provide both mechanistic interpretability and nonlinear modeling capacity, enabling robust inference of feedback-containing regulatory structures under noisy and incomplete perturbation conditions. Repeated inference rounds further improve the stability and reproducibility of local causal networks.

In Phase III (global network aggregation), SPIDER integrates locally inferred causal subgraphs into a coherent global regulatory network through ensemble-based consensus reconstruction. Because individual genes can be repeatedly sampled across distinct perturbation contexts, regulatory relationships are supported by multiple independent local inference processes. Directional inconsistencies among local networks are resolved through consensus optimization, improving the structural consistency and robustness of the final network. This local-to-global reconstruction strategy enables SPIDER to infer regulatory relationships beyond the directly perturbed genes while maintaining causal reliability under sparse perturbation conditions.

Although developed for gene regulatory networks, SPIDER provides a general causal inference framework for complex systems characterized by sparse interventions and feedback structures. By combining static structural priors with dynamic causal responses, SPIDER offers a scalable approach for reconstructing causal architectures, elucidating regulatory mechanisms, and supporting predictive models of biological systems.

### SPIDER enables accurate reconstruction of cyclic regulatory networks under sparse perturbation conditions

To systematically evaluate SPIDER’s ability to reconstruct cyclic causal networks under various conditions, we generated synthetic benchmarks spanning a range of network sizes and perturbation densities. Following established simulation protocols^15^ (Supplementary Note 1), we constructed networks containing 50, 100, 200, and 500 nodes. For each network configuration, we generated 20,000 observational samples representing unperturbed states and 5,000 intervention samples under different perturbation densities (20%, 40%, 60%, 80%, and 100%). Each configuration was independently simulated five times, and averaged results were used for performance comparison (Supplementary Note 2). SPIDER was benchmarked against four representative causal discovery methods, including NODAGS-Flow^15^, Bicycle^16^, LLC^14^, and NOTEARS^17^, using area under the precision–recall curve (AUPRC), area under the receiver operating characteristic curve (AUROC), and F1 score as evaluation metrics.

Across all network scales and perturbation densities, SPIDER consistently achieved superior reconstruction accuracy compared with existing approaches (Fig. 2a– c). Averaged across all simulation settings, SPIDER achieved an AUPRC of 0.770, substantially exceeding Bicycle (0.451), NODAGS-Flow (0.467), NOTEARS (0.257), and LLC (0.340), corresponding to improvements of 70.7%, 64.9%, 199.5%, and 126.7%, respectively. Similar advantages were observed in AUROC and F1 score, where SPIDER achieved average values of 0.967 and 0.740, respectively, outperforming all competing methods. These results indicate that SPIDER can reliably recover cyclic causal structures across diverse network complexities.

**Fig. 2.**
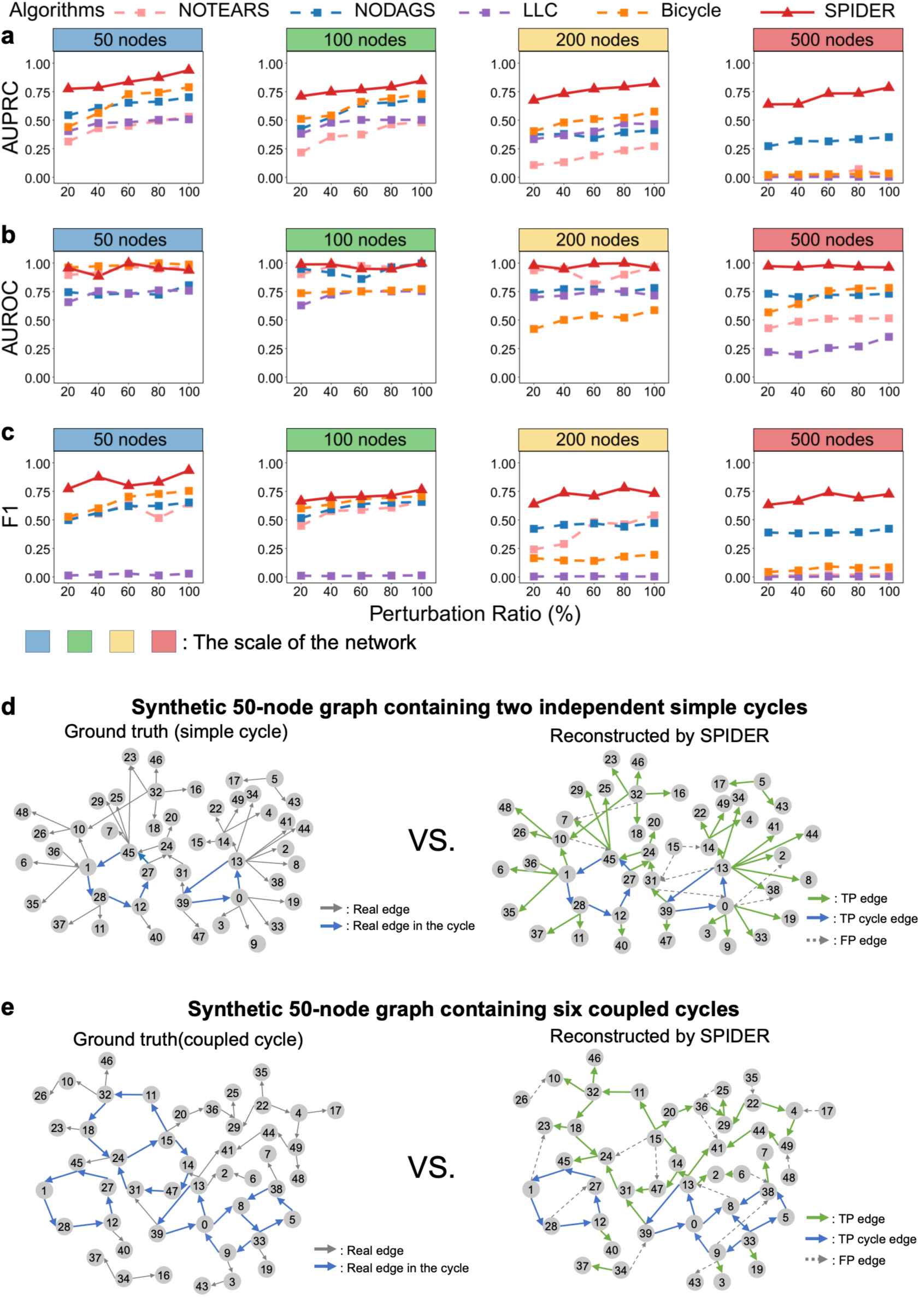
Performance of SPIDER and baseline methods for reconstructing cyclic causal networks on synthetic datasets. **a**, Line plots of mean AUPRC as a function of perturbation density for each network size and method. **b**, Mean AUROC under the same conditions. **c**, Mean F1 score under the same conditions. **d**, Reconstruction of simple cyclic structures by SPIDER. TP edges are shown in green, FP edges as dashed grey lines, and TP cyclic edges in blue. **e**, Reconstruction of synergetic cyclic structures, with edge classifications encoded as in d.

Importantly, SPIDER maintained high accuracy under highly sparse perturbation settings, where causal reconstruction becomes particularly challenging. In the most stringent condition, consisting of a 50-node network with only 20% perturbation density (10 perturbed genes), SPIDER achieved an AUPRC of 0.775 and an F1 score of 0.772, ranking first among all evaluated methods. Its AUROC reached 0.957, differing by only 0.005 from the best-performing method. Moreover, when network size increased from 50 to 500 nodes under the lowest perturbation density, SPIDER maintained AUROC values above 0.95, demonstrating robustness to increasing network complexity. In contrast, competing methods generally required higher perturbation coverage to achieve comparable performance. For example, Bicycle and NODAGS-Flow showed substantial improvements only when perturbation density exceeded 40% in small-to-medium networks, with performance approaching saturation at higher coverage levels (Supplementary Fig. 1). These observations support the rationale behind SPIDER’s local inference strategy, where maintaining sufficient perturbation information within each sampled neighborhood enables reliable causal reconstruction while avoiding the intractability of global inference under sparse interventions.

We next examined whether SPIDER could accurately recover feedback structures, a defining characteristic of biological regulatory networks. Two additional 50-node synthetic benchmarks were generated, including networks containing two independent simple loops and networks containing six coupled loops with shared regulatory components (Supplementary Note 3). Reconstruction accuracy was assessed using structural Hamming distance (SHD), which measures the number of edge additions, deletions, and reversals required to transform the inferred graph into the ground truth. SPIDER accurately recovered the underlying cyclic structures, achieving an SHD of 8 for a 48-edge network and correctly identifying all simple feedback loops (Fig. 2d, e). In more complex networks containing coupled loops, occasional errors in edge orientation occurred, particularly at shared regulatory junctions; however, the majority of regulatory relationships within these feedback structures were preserved. These results demonstrate the robustness of SPIDER in resolving cyclic regulatory architectures with varying levels of topological complexity. Finally, SPIDER showed consistent performance across networks generated from different functional forms, including both linear and nonlinear regulatory relationships, under sparse perturbation conditions (Supplementary Fig. 2), further demonstrating its generalizability across diverse causal systems.

### SPIDER recovers biologically relevant cyclic regulatory structures from real perturbation datasets

To evaluate SPIDER’s ability to reconstruct causal regulatory networks in real biological systems, we applied it to two independent Perturb-seq datasets spanning distinct species and cellular contexts. The first dataset was generated from mouse bone marrow-derived dendritic cells (BMDCs)^18^ and contains transcriptional responses of 104 genes following perturbation of 10 key transcription factors under lipopolysaccharide (LPS) stimulation. The second dataset consists of a human brain developmental Perturb-seq resource^19^, which profiles regulatory relationships among 20 brain-development-associated transcription factors and 167 target genes in chimeric brain organoids. These datasets provide test cases for evaluating causal network reconstruction across immune activation and neuronal development systems.

We first assessed whether SPIDER could recover experimentally supported regulatory architectures. In both datasets, the networks reconstructed by SPIDER showed strong agreement with the available reference structures, recovering major regulatory patterns and accurately capturing known causal relationships (Fig. 3a,b). We further quantitatively compared SPIDER with four representative causal discovery methods, including NODAGS-Flow^15^, Bicycle^16^, LLC^14^, and NOTEARS^17^. To ensure a fair comparison, we independently optimized hyperparameters for each method on the corresponding dataset (see Methods). SPIDER consistently achieved the highest performance across all evaluation metrics, demonstrating superior discrimination between causal and non-causal regulatory relationships under sparse perturbation conditions. Compared with Bicycle, the baseline method, SPIDER improved AUCPRC by 30.4% on the BMDC dataset and by 49.4% on the human brain dataset (Fig. 3c,d).

**Fig. 3.**
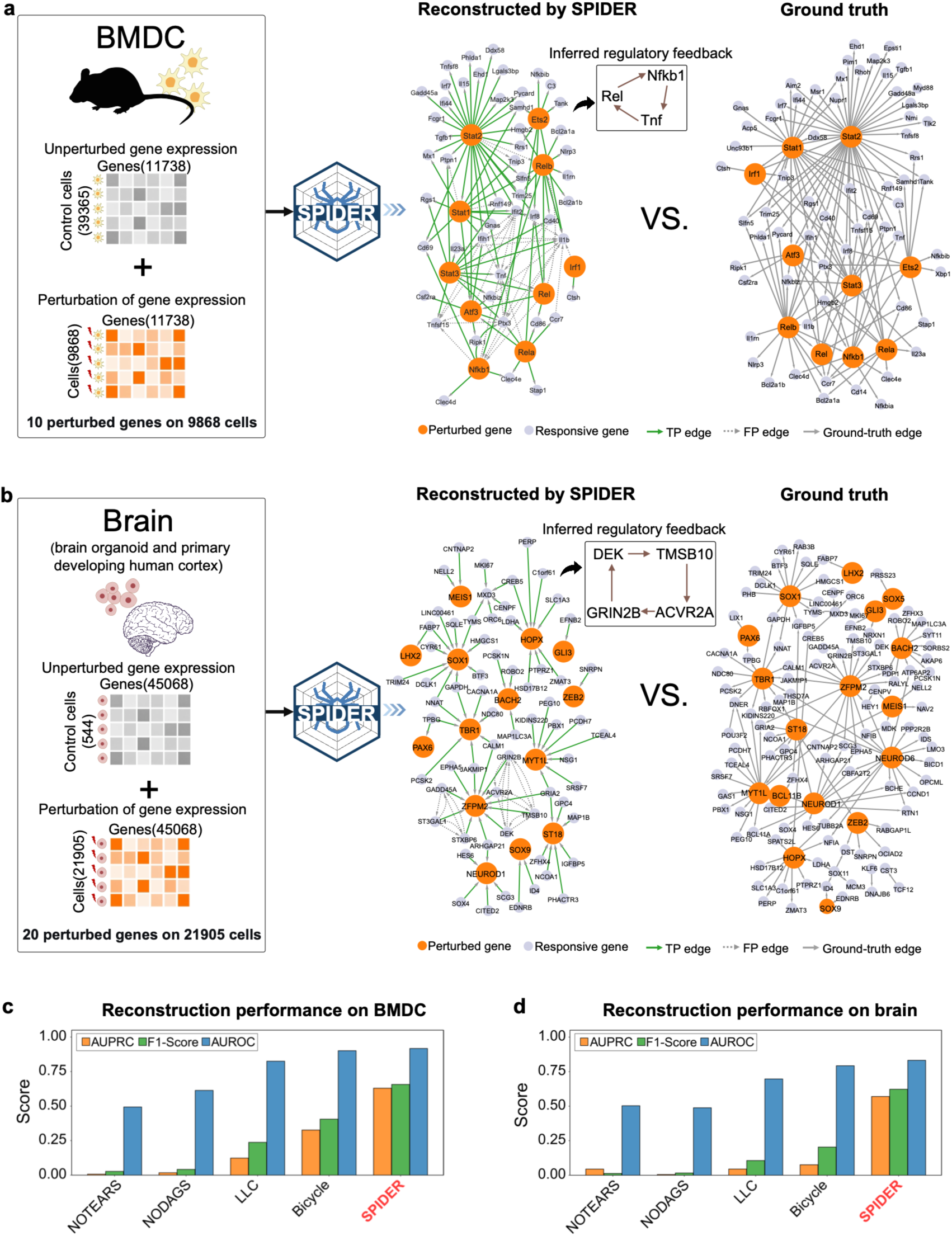
SPIDER reconstruction of causal regulatory networks and benchmark performance against baseline methods on real biological datasets. **a**, Comparison of the ground-truth and SPIDER-reconstructed regulatory networks for BMDC Perturb-seq data. The validated Rel→Nfkb1→Tnf→Rel feedback cycle predicted by SPIDER is boxed. TP edges are shown in green and FP edges as dashed grey lines. **b**, Comparison of the ground-truth and SPIDER-inferred regulatory networks for human brain organoid Perturb-seq data. Node and edge annotations are as in a. **c**, Benchmark performance of SPIDER and baseline methods on the BMDC dataset, assessed using AUCPRC, AUROC, and F1 score. The best-performing value for each metric is shown for each method after independent hyperparameter tuning. **d**, Benchmark performance of SPIDER and baseline methods on the human brain organoid dataset using the same metrics as in c. Values represent the best-performing results for each method after independent hyperparameter tuning.

Beyond recovering annotated regulatory interactions, we next asked whether SPIDER could uncover biologically meaningful cyclic structures that are difficult to identify using conventional approaches. Importantly, reference networks for these datasets are incomplete, as they are primarily derived from strong transcriptional responses associated with individual perturbations and therefore do not comprehensively capture feedback regulation. Despite this limitation, SPIDER identified multiple biologically supported feedback circuits that were absent from both the reference networks and baseline predictions. In the BMDC dataset, SPIDER recovered a positive feedback loop involving *Rel*→*Nfkb1*→*Tnf*→*Rel* (Fig. 3a), a regulatory circuit known to amplify inflammatory signaling and sustain immune activation^20–23^. Briefly, *Rel* activates *Nfkb1* transcription; *Nfkb1* promotes *Tnf* expression; and *TNF-α* signaling subsequently reinforces Rel activation through *NF-κB* pathway regulation. In the human brain dataset, SPIDER identified another cyclic regulatory module, *GRIN2B*→*DEK*→*TMSB10*→*ACVR2A*→*GRIN2B* (Fig. 3b), connecting neuronal signaling with transcriptional regulation and growth-factor-associated pathways^24–27^. Each regulatory relationship within this loop is supported by previous studies (Supplementary Note 4). These results demonstrate that SPIDER can recover hidden cyclic regulatory architectures beyond incomplete experimental annotations, highlighting its ability to reveal biologically meaningful causal structures that remain inaccessible to conventional sparse perturbation-based approaches.

### SPIDER enables reconstruction of large regulatory networks from sparse perturbation data

To evaluate whether SPIDER can reconstruct relatively large causal regulatory networks from limited perturbational information, we applied it to a large-scale Perturb-seq dataset under a controlled sparse perturbation setting. We selected a Perturb-CITE-seq dataset profiling immune checkpoint inhibitor (ICI) resistance in melanoma cells following interferon-gamma (IFN-γ) stimulation^28^. This dataset contains CRISPR knockout perturbations targeting 248 genes, including 87,590 perturbed cells and 10,288 unperturbed control cells, providing a realistic system for evaluating causal reconstruction when perturbation coverage is substantially incomplete (Fig. 4a).

**Fig. 4.**
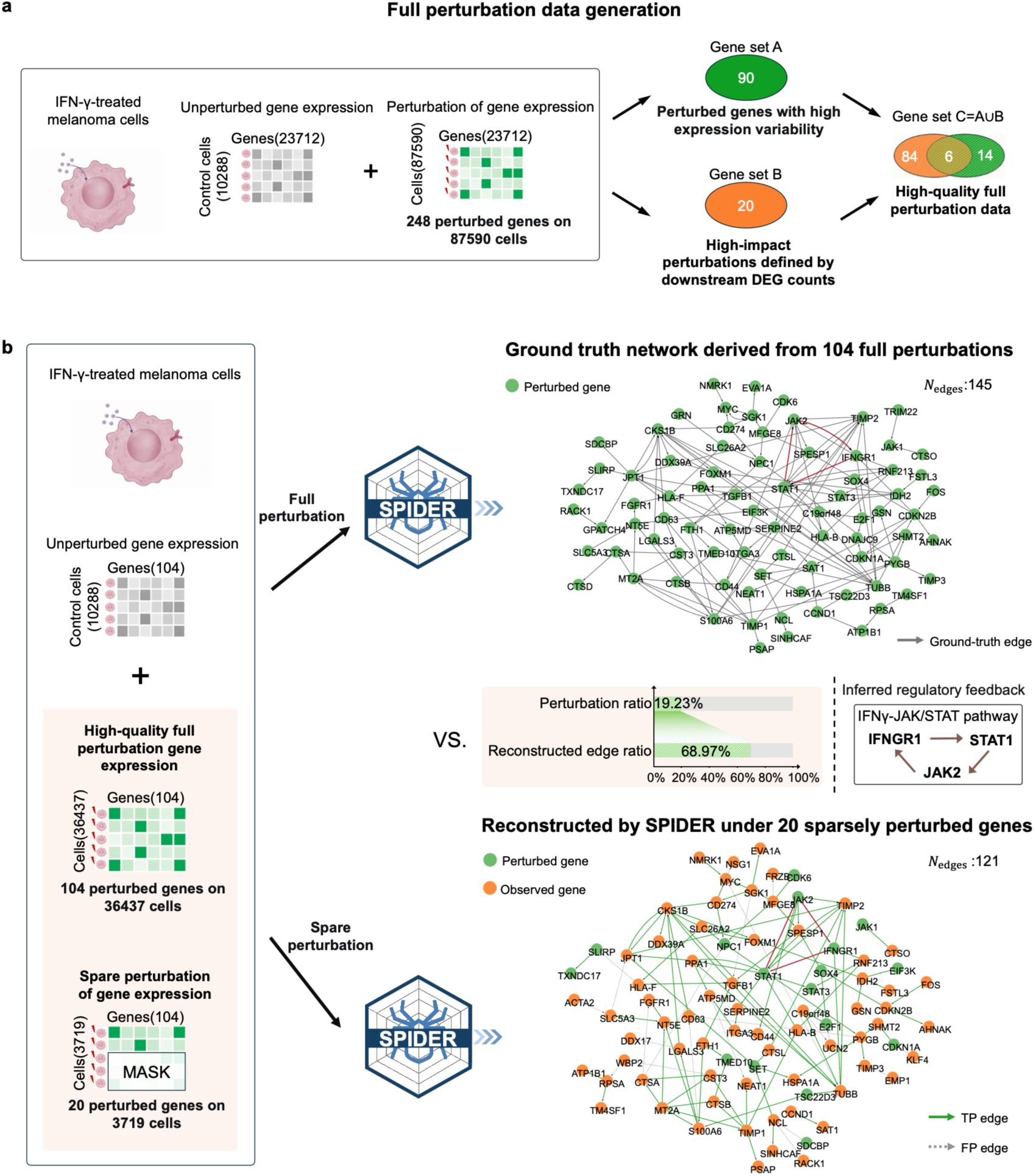
Validation of SPIDER’s scalability for causal networks under sparse perturbation conditions. **a**, Schematic workflow for generating a high-quality full-perturbation benchmark dataset from single-cell transcriptomes of IFN-γ-treated melanoma. **b**, Comparison of network topology reconstructed from full and sparse perturbations. Top, the ground-truth regulatory network reconstructed by SPIDER from 104 full perturbations. Bottom, the network reconstructed under a sparse setting using only 20 perturbed genes, achieving an edge recovery rate of 68.97% and identifying a key inferred regulatory feedback cascade involving *IFNGR1*, *STAT1*, and *JAK2*. Green nodes represent perturbed genes, orange nodes denote observed downstream genes, and solid green arrows indicate TP edges.

We first established a reference regulatory network using dense perturbation coverage, where all available perturbations were incorporated to maximize causal identifiability. Among the 248 perturbed genes, we selected 90 genes with highly variable expression patterns and further included 20 genes that induced the strongest downstream transcriptional responses, reflecting the observation that perturbation of key regulators can propagate effects across broader regulatory programs. This resulted in a final set of 104 perturbations, from which a reference causal network containing 145 regulatory edges was reconstructed (Fig. 4a).

We next simulated a sparse perturbation scenario in which only 20 of the 104 genes were treated as observed perturbations, while the remaining genes were considered unperturbed. Despite the substantially reduced intervention coverage, SPIDER successfully reconstructed a large fraction of the reference regulatory architecture. Specifically, SPIDER first inferred a causal structural skeleton from the 10,288 unperturbed control cells, which provided topology-guided constraints for expanding the inference space around perturbed genes. By performing local cyclic causal inference within these constrained neighborhoods and integrating the resulting subgraphs through ensemble consensus, SPIDER recovered 100 of the 145 reference regulatory edges, corresponding to an edge recovery rate of 68.97% (Fig. 4b).

Beyond overall edge recovery, SPIDER accurately reconstructed biologically meaningful feedback regulation under sparse perturbation conditions. Notably, the inferred network recovered the canonical *IFN-γ–JAK/STAT* feedback circuit, represented by *IFNGR1*→*STAT1*→*JAK2*→*IFNGR1* (Fig. 4b), a key regulatory module involved in interferon signaling and immune response regulation^29^. To further rigorously validate the scalability of the SPIDER framework for causal regulatory network reconstruction, we performed additional validation experiments on the classic Norman Perturb-seq dataset^30^ (Supplementary Notes 5, 6 and Supplementary Figs. 3, 4). Together, these results demonstrate that SPIDER can leverage limited perturbational information to reconstruct substantially larger causal regulatory architectures, providing a scalable solution for network inference in biological systems where comprehensive perturbation coverage is difficult to achieve.

### SPIDER identifies cyclic regulatory modules driving β-cell state transition in type 2 diabetes

Cell-state transitions are governed by coordinated changes in regulatory networks rather than isolated molecular alterations. To assess whether SPIDER could identify causal regulatory architectures underlying disease-associated state transitions, we applied it to a Perturb-seq dataset of T2D pancreatic islet cells^31^. This dataset profiled perturbations of nine key regulators, including *AFF3*, *CNBP*, *SCAND1*, *BACH2*, *CUX2*, *SMAD2*, *JUND*, *MAFA*, and *SIX3*, in human β-cell models. Following quality control and gene filtering, 3,562 high-quality single-cell profiles were retained, including 254 unperturbed control cells. Using SPIDER, we reconstructed a causal regulatory network containing 385 genes and 1,059 regulatory relationships (Fig. 5a). (see Methods)

**Fig. 5.**
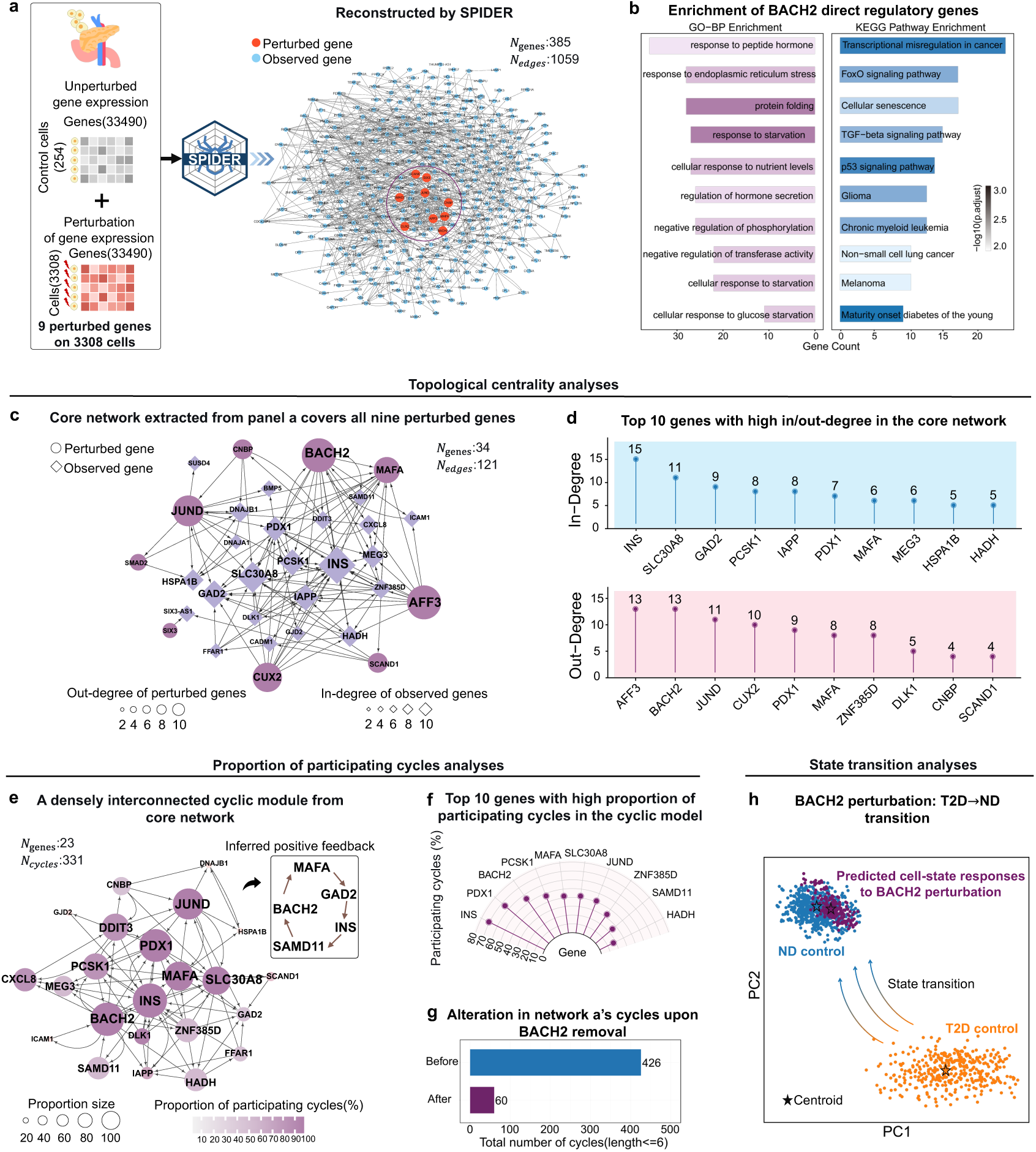
SPIDER uncovers key regulatory cycles and factors governing β-cell state transitions in type 2 diabetes. **a**, Perturb-seq data from T2D islets (left) and the global causal regulatory network reconstructed from these data using SPIDER (right). **b**, GO biological-process (left) and KEGG pathway (right) enrichment analyses of genes regulated by *BACH2*. **c**, Core regulatory subnetwork extracted from a, comprising 34 genes and 121 high-confidence edges and containing all nine regulators identified in the T2D dataset. **d**, The top 10 genes in the core subnetwork ranked by in-degree (top) and out-degree (bottom). **e**, A cyclic module comprising 23 genes from the core subnetwork. The boxed region highlights the feedback cycle *BACH2*→*MAFA*→*GAD2*→*INS*→ *SAMD11* → *BACH2*. **f**, The top 10 genes in the core subnetwork ranked by the proportion of identified cycles in which they participate. Cycles were identified using NetworkX and contained at most six nodes. **g**, Number of cycles in the reconstructed network before and after removal of *BACH2*. **h**, Principal component analysis of GEARS-predicted transcriptomic profiles following *BACH2* perturbation in the T2D context, together with transcriptomic profiles from unperturbed T2D and ND groups.

Topological analysis of the reconstructed network revealed *BACH2* and *MAFA* as central regulatory hubs. This observation was consistent with previous studies showing that *BACH2* perturbation can reverse pathological β-cell states and restore features associated with non-diabetic phenotypes. To investigate the functional context of *BACH2* regulation, we performed gene–set enrichment analysis on genes directly regulated by *BACH2*. These targets were significantly enriched in pathways associated with peptide hormone response (*p* < 4 × 10⁻⁴), starvation response (adjusted *p* ≈ 1 × 10⁻³), maturity-onset diabetes of the young (*p* < 3 × 10⁻³), and FoxO signaling (*p* < 4 × 10⁻³) (Fig. 5b), highlighting the involvement of *BACH2*-centered regulation in insulin production and β-cell stress adaptation. Similarly, *MAFA,* a key transcription factor involved in β-cell maturation and insulin transcription, displayed 15 direct regulatory connections, including positive regulation of *GAD2* and *PCSK1*. The inferred *MAFA*→*PCSK1*→*INS* regulatory module further supported its potential role in controlling insulin secretion capacity^32,33^ (Fig. 5c and Supplementary Fig. 5).

To further characterize the regulatory architecture associated with disease-state transition, we extracted a high-confidence core subnetwork consisting of 34 genes and 121 causal regulatory relationships, encompassing all nine perturbed regulators (Fig. 5c) (see Methods). Within this module, *BACH2* showed the highest connectivity (degree = 13), directly regulating genes involved in β-cell function, including *MAFA*, *INS*, *SLC30A8*, *PCSK1*, *PDX1*, *IAPP*, and *DDIT3* (Fig. 5d). Notably, this core regulatory module exhibited extensive cyclic organization, with 23 of the 34 genes (67.6%) participating in interconnected feedback structures (Fig. 5e). Using NetworkX-based cycle enumeration, we identified 331 elementary cycles containing up to six nodes. Among these cycles, *BACH2* participated in 182 (54.9%), positioning it as a central component of the cyclic regulatory architecture (Fig. 5f). Genes within these feedback structures were strongly associated with T2D-related β-cell dysfunction, including regulators of insulin synthesis and β-cell identity such as *PDX1* and *PCSK1*, suggesting that *BACH2* may coordinate disease-state transitions through a highly interconnected regulatory network.

To evaluate the functional importance of *BACH2* within this cyclic architecture, we simulated *BACH2* removal from the reconstructed network. Deletion of *BACH2* reduced the number of detectable cycles from 426 to 60, indicating that *BACH2* is critical for maintaining the integrity of the disease-associated feedback structure (Fig. 5g). Furthermore, to assess whether *BACH2* perturbation could drive phenotypic state transition, we trained GEARS^34^ on the T2D perturbation dataset to predict transcriptional responses following *BACH2* perturbation. Principal component analysis showed that predicted *BACH2*-perturbed cells clustered closely with non-diabetic control cells and were clearly separated from T2D controls (Fig. 5h) (see Methods), supporting the ability of *BACH2* perturbation to shift diseased cells toward a non-diabetic state.

As an example of SPIDER-enabled mechanistic discovery, we identified a cyclic regulatory circuit *BACH2*→*MAFA*→*GAD2*→*INS*→*SAMD11*→*BACH2* (Fig. 5e), suggesting a potential feedback mechanism underlying β-cell functional impairment in T2D (Supplementary Note 7). This regulatory circuit was further supported by analysis of an independent human pancreatic islet single-cell RNA-seq dataset (GSE98887; 6,137 cells from four non-diabetic and six T2D donors) (Supplementary Figs. 6). Together, these results demonstrate that SPIDER can identify disease-relevant causal regulators by resolving higher-order cyclic regulatory architectures, providing insights into how feedback-driven networks govern cellular state transitions.

### SPIDER captures context-dependent regulatory programs in melanoma cells under distinct immune conditions

Cellular regulatory systems dynamically adapt to environmental changes by reorganizing causal interactions among regulatory components. To investigate whether SPIDER can resolve context-dependent regulatory architectures, we applied it to melanoma cells exposed to three immune-related conditions: untreated control cells (57,627 cells), interferon-gamma (IFN-γ)-treated cells (87,590 cells), and melanoma cells co-cultured with patient-derived tumor-infiltrating lymphocytes (TILs) (73,114 cells). These Perturb-seq datasets, generated primarily from melanoma cells with minimal T-cell contamination, collectively profiled CRISPR knockout perturbations targeting 248 genes. We first performed differential gene expression analysis comparing perturbed and unperturbed melanoma cells across all experimental conditions (Supplementary Fig. 7). Building on the scalability demonstrated above, we reconstructed causal regulatory networks for each condition, covering 212 unique perturbed genes (273 perturbations in total) (Supplementary Fig. 8). The resulting networks contained distinct regulatory architectures, comprising 2,322 edges in control cells, 1,559 edges under IFN-γ stimulation, and 1,964 edges during TIL co-culture (Fig. 6a).

**Fig. 6.**
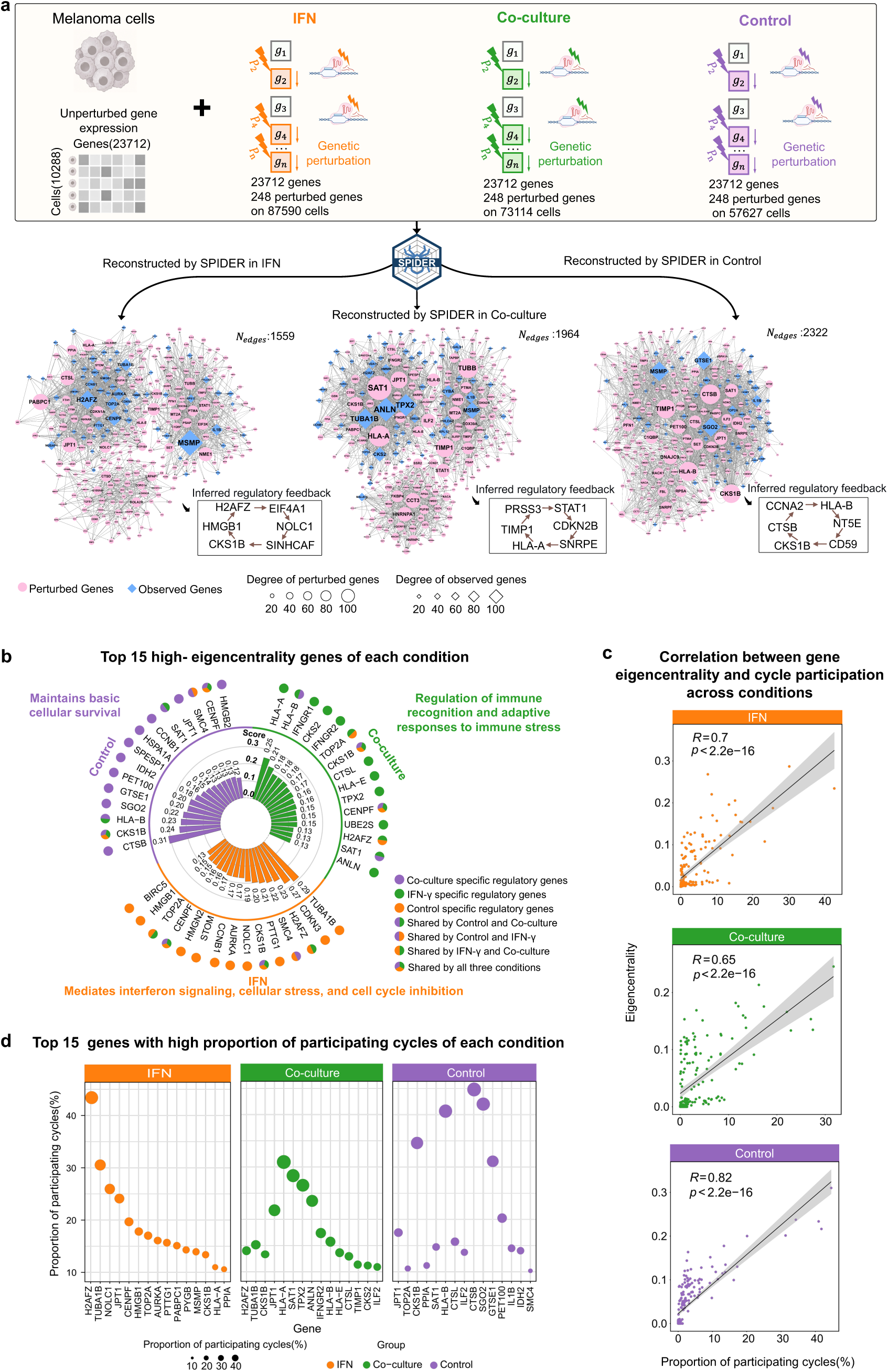
SPIDER-based comparison of condition-specific causal regulatory networks in melanoma cells. **a**, Schematic workflow for inferring causal networks from the same perturbation set applied to melanoma cells cultured under IFN-γ treatment, co-culture, and control conditions. Network visualizations show perturbed genes as pink nodes and observed genes as blue diamonds; node size is proportional to degree. Boxes highlight core regulatory circuits specific to each condition. **b**, Radial bar charts showing the top 15 genes ranked by eigenvector centrality in each condition. Bar length indicates the centrality score, and colour denotes the culture condition. **c**, Scatter plots showing the Spearman correlation between eigenvector centrality and the proportion of identified cycles involving each gene in the three conditions. Grey lines indicate linear-regression fits with 95% confidence intervals. **d**, Scatter plots showing the top 15 genes ranked by the proportion of identified cycles in each condition. Point size is proportional to the cycle-participation proportion.

We first examined whether SPIDER could identify condition-specific regulatory programs from the inferred causal networks. Topological characterization of core nodes in all reconstructed networks was performed via calculation of node out-degree and in-degree (Supplementary Fig. 9). Eigenvector centrality analysis then revealed distinct regulatory organizations across the three conditions (Fig. 6b). In IFN-γ-treated melanoma cells, highly influential regulators were predominantly associated with stress adaptation and cell-cycle regulation, with *TUBA1B*, *CDKN3*, and *H2AFZ* among the top-ranked nodes, consistent with the antiproliferative effects induced by IFN-γ signaling^35–37^. In TIL co-culture conditions, highly central genes were enriched for immune recognition and adaptive stress responses, including *HLA-A*, *HLA-B*, *HLA-E*, interferon receptors (*IFNGR1/2*), and cell-cycle regulators such as *CKS1B* and *TOP2A*, reflecting coordinated adaptation to immune pressure^38,39^. In contrast, control cells exhibited a more distributed regulatory architecture associated with basal cellular homeostasis. Several melanoma survival-associated genes, including *CKS1B*, *CENPF*, and *TOP2A*, maintained high centrality across all conditions, indicating that SPIDER distinguishes conserved regulatory programs from context-dependent regulatory responses. (Fig. 6b).

To further determine whether these influential regulators participated in coordinated causal circuits, we quantified the relationship between network influence and regulatory loop participation. Across all conditions, eigenvector centrality showed strong positive correlations with functional loop involvement (control: R = 0.82; IFN-γ: R = 0.70; TIL co-culture: R = 0.65; all *p* < 2.2 × 10⁻¹⁶), indicating that highly influential regulators preferentially participate in coordinated regulatory circuits (Fig. 6c). Representative examples further illustrated this relationship: *H2AFZ* showed extensive participation in IFN-γ-associated stress circuits; *HLA-A* served as a central component of immune recognition circuits, whereas *ANLN* and *TPX2* contributed to structural adaptation programs under immune pressure during TIL co-culture; and *CTSB* integrated metabolic and proliferation-related regulation under basal conditions (Fig. 6b,d). Beyond these condition-specific regulatory genes, we uncovered a densely interconnected cyclic module for each experimental condition (see Supplementary Figs. 10, 11, and 12). These findings demonstrate that SPIDER reconstructs causal architectures whose topological organization corresponds to distinct biological states and environmental constraints^40–44^.

We next investigated whether SPIDER could identify regulatory circuits specifically associated with each stimulation condition (Fig. 6a). In control melanoma cells, the inferred circuit *CCNA2*→*HLA-B*→*NT5E*→*CD59*→*CKS1B*→*CTSB* was primarily associated with cell-cycle regulation, metabolism, and basal immune surveillance, representing a homeostatic regulatory state (Supplementary Note 8). Under IFN-γ stimulation, SPIDER identified the circuit *EIF4A1*→*NOLC1*→*SINHCAF*→*CKS1B*→*HMGB1*→*H2AFZ*, which was centered on chromatin regulation and stress adaptation, consistent with interferon-induced cellular responses (Supplementary Note 9). In contrast, TIL co-culture induced a distinct causal circuit *PRSS3*→*STAT1*→*CDKN2B*→*SNRPE*→*HLA-A*→*TIMP1*, characterized by immune recognition and microenvironmental adaptation, reflecting coordinated regulation between immune sensing, signal integration, and tumor-cell response (Supplementary Note 10). These condition-specific circuits highlight the ability of SPIDER to uncover distinct causal regulatory programs associated with different environmental pressures.

Together, these results demonstrate that SPIDER can reconstruct context-dependent causal regulatory architectures that capture both conserved regulatory mechanisms and condition-specific adaptations. By resolving treatment-associated causal circuits rather than merely differential transcriptional responses, SPIDER provides a framework for dissecting how tumor cells reorganize regulatory programs in response to diverse immune environments and for identifying context-specific therapeutic vulnerabilities.

### SPIDER enables interpretable in silico prediction of withheld perturbation responses

Predicting transcriptional responses to perturbations excluded during causal network reconstruction provides a stringent test of whether an inferred regulatory architecture captures underlying intervention logic. A well-resolved causal regulatory network should enable the propagation of perturbation effects along learned regulatory paths, allowing response prediction beyond the perturbations directly used for network inference (Fig. 7a). To evaluate this capability, we performed an in silico withheld perturbation analysis using a CRISPR-based Perturb-seq dataset from H1 human embryonic stem cells (hESCs), comprising 221,273 cells, 18,080 genes, and 150 experimentally profiled perturbations. After filtering low-variability genes and assessing perturbation effects, we retained 7,189 genes and 145 perturbations for causal reconstruction and prediction analysis. These perturbations were divided into a reconstruction set of 130 genes and a withheld set of 15 perturbations that were excluded from network inference and reserved exclusively for prediction evaluation. To reconstruct the global causal network, we generated 900 topology-guided perturbation subsets through iterative sampling. Each subset contained 60 randomly selected reconstruction perturbations and 40 observed genes, with repeated sampling of genes across subsets to improve the stability of local causal inference (see Supplementary Note 11). The resulting ensemble network was subsequently used to predict the transcriptional responses associated with the withheld perturbations.

**Fig. 7.**
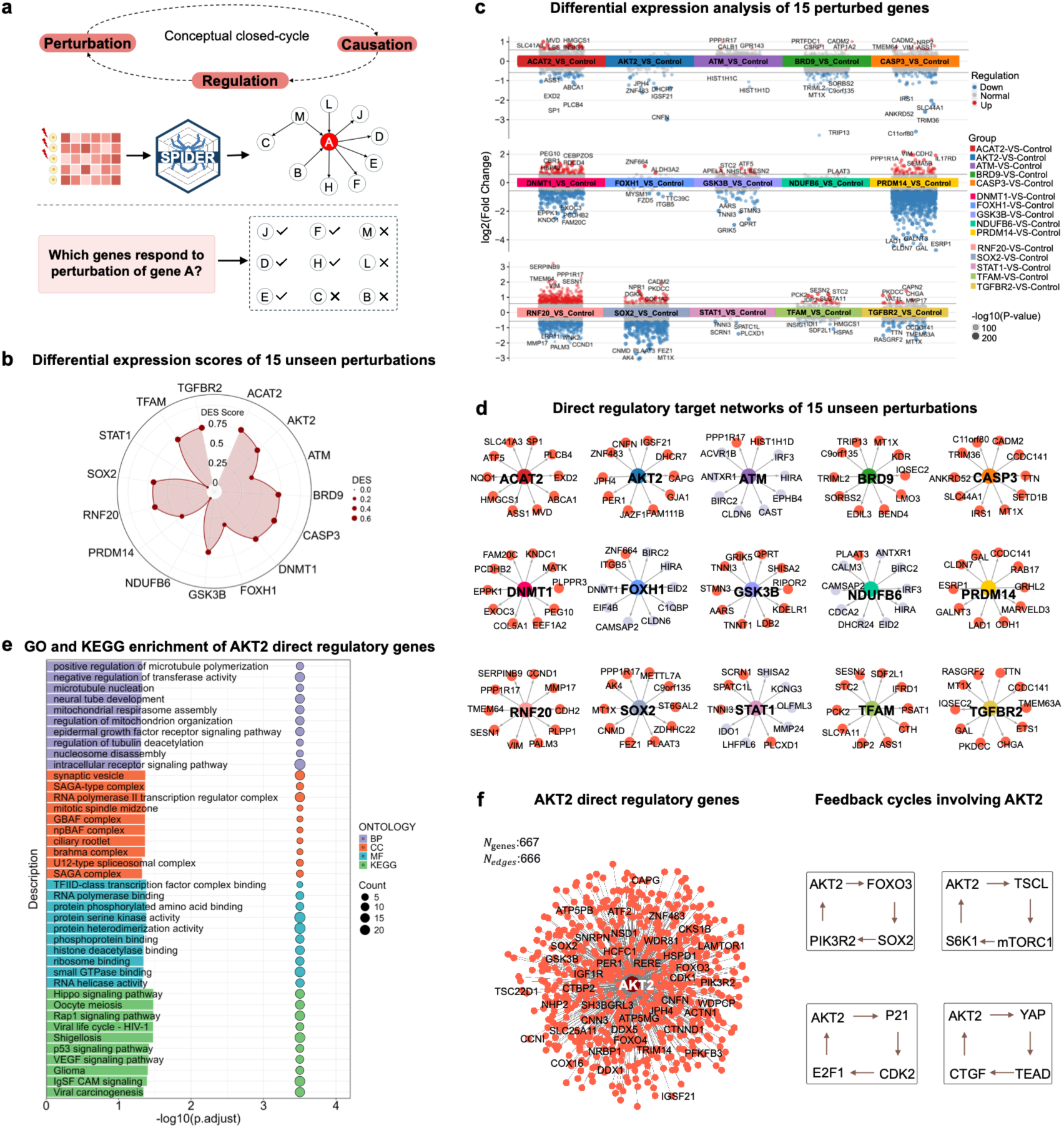
SPIDER-based inference of transcriptional responses to unseen genetic perturbations. **a**, Conceptual and mechanistic framework for network-based response inference. Top, the closed-loop causal-inference framework linking an unseen perturbation to the topology of the reconstructed global network. Bottom, unperturbed and perturbed transcriptomes are used by SPIDER to infer responsive genes, denoted by tick marks, and non-responsive genes, denoted by crosses, for a target perturbation. **b**, Polar plot of the DES for 15 pre-selected unseen perturbations in human embryonic stem cells. The radial axis ranges from 0 to 1.0; higher scores indicate greater efficacy, and red-dot size is proportional to the score. **c**, Volcano plot summarizing differential expression analysis between perturbation and control groups for the 15 unseen perturbation genes. The vertical axis shows the log2 fold change. Red and blue dots denote DEGs, defined as |log2 fold change| > 0.58, adjusted P-value < 0.05; upregulated and downregulated genes are labelled. **d**, Direct regulatory target networks for the 15 unseen perturbation genes. Each subnetwork displays the unseen perturbation gene (colored node) and its first-order regulatory neighbors. **e**, GO and KEGG pathway enrichment analysis for genes directly regulated by *AKT2*. The vertical axis lists enriched terms, coloured by ontology type, and the horizontal axis shows -log10 (adjusted P). Dot size indicates the number of genes in each term. **f**, *AKT2*-centred direct regulatory network comprising 667 nodes and 666 edges (left) and functional pathways involving *AKT2* (right).

To quantify prediction accuracy, we developed a differential expression score (DES) that measures the agreement between predicted causal targets and experimentally observed transcriptional responses (see Methods). For each withheld perturbation, direct regulatory targets were ranked according to their inferred causal weights, and this ranked list was compared with experimentally identified differentially expressed genes (DEGs). SPIDER achieved strong predictive performance for 10 of the 15 withheld perturbations, with DES values exceeding 0.65; six perturbations achieved scores above 0.70, and *CASP3* reached the highest score (DES = 0.758) (Fig. 7b). The remaining five perturbations showed lower DES values, primarily because their experimentally measured transcriptional responses were limited. For example, *STAT1* and *NDUFB6* exhibited only four and one detectable DEGs, respectively, reducing the statistical power for evaluating prediction agreement (Fig. 7c). Importantly, regulatory relationships involving these perturbations were present within the reconstructed network, although some true downstream targets were not ranked among the highest causal-weight edges (Fig. 7d). Together, these results demonstrate that SPIDER-derived causal networks can support robust in silico prediction of responses for perturbations withheld during network reconstruction, while providing mechanistic explanations for observed transcriptional changes. Furthermore, analysis of network connectivity revealed no significant association between perturbation degree and DES performance, indicating that prediction accuracy was robust across diverse regulatory contexts (Supplementary Fig. 13).

Beyond response prediction, the reconstructed causal network enabled identification of biologically meaningful regulatory architectures underlying hESC identity. *AKT2* emerged as a major regulatory hub, participating in 666 inferred interactions. Genes directly connected to *AKT2* were significantly enriched in pathways associated with pluripotency maintenance and proliferation, including *EGFR* and Hippo signaling^45^, the *SAGA* transcriptional coactivator complex^46^, and nucleosome assembly and mitochondrial organization programs that support epigenetic and metabolic regulation of pluripotent states^47,48^ (Fig. 7e). SPIDER further recovered a feedback circuit involving *AKT2*→*FOXO3*→*SOX2*→*PIK3R2*→*AKT2*, suggesting a regulatory mechanism contributing to pluripotency maintenance (Fig. 7f). Mechanistically, *AKT2*-mediated phosphorylation promotes *FOXO3* cytoplasmic retention and transcriptional inhibition, relieving repression of *SOX2* and enabling downstream activation of *PIK3R2*, which reinforces *PI3K*–*AKT* signaling activity^49–53^. In addition to the canonical feedback cycle, SPIDER also identified multiple regulatory circuits involving the *mTORC1*, *P21/CDK2*, and *YAP/TEAD* pathways. For the detailed regulatory relationships of these cycles (see Supplementary Notes 12, 13, and 14). These findings demonstrate that SPIDER not only generalizes causal inference to perturbations excluded from network reconstruction but also reveals higher-order regulatory architectures underlying cellular states.

## Discussion

Perturbation experiments provide direct evidence for establishing causal relationships in biological systems, yet their limited coverage remains a fundamental obstacle to reconstructing comprehensive regulatory architectures. Most causal discovery approaches implicitly assume that sufficient interventions are available to identify regulatory structures, an assumption that is rarely satisfied in complex biological systems. SPIDER addresses this challenge by introducing a different perspective for sparse perturbation inference: instead of attempting to reconstruct a large-scale causal network directly from incomplete interventions, it decomposes the problem into a series of locally identifiable causal inference tasks guided by regulatory structures encoded in unperturbed cells. By integrating static structural constraints with dynamic cyclic causal discovery and ensemble-based network aggregation, SPIDER enables progressive expansion from reliable local regulatory relationships toward global causal architectures. This framework demonstrates that sparse perturbation information, when combined with appropriate biological constraints, can support causal reconstruction beyond directly interrogated genes.

A key conceptual advance of SPIDER is its ability to resolve cyclic regulatory architectures under limited perturbation coverage. Biological regulation is inherently organized through feedback structures that maintain cellular homeostasis, stabilize cell states, and drive transitions during development and disease progression. However, these cyclic relationships are difficult to recover because many existing causal discovery methods rely on acyclic assumptions or require dense interventions to resolve feedback dependencies. By combining topology-guided local cyclic causal inference with complementary causal modeling strategies, SPIDER captures nonlinear regulatory dependencies while preserving interpretable causal structures. Across synthetic benchmarks and diverse biological systems, including immune, neural, metabolic, cancer, and stem cell contexts, SPIDER consistently reconstructed causal regulatory architectures and identified feedback modules associated with cellular states and transitions. These results establish a general strategy for studying cyclic biological systems where comprehensive perturbational profiling remains impractical.

The ability of SPIDER to extract causal information from sparse interventions arises from three interconnected design principles. First, the causal structural skeleton learned from unperturbed cells provides a biologically informed constraint that restricts causal exploration to informative regulatory neighborhoods, reducing spurious inference while improving computational efficiency. Second, the integration of complementary causal models enables SPIDER to balance nonlinear expressiveness, mechanistic interpretability, and robustness to measurement noise. Third, the local-to-global ensemble strategy allows regulatory relationships inferred from partially overlapping perturbation contexts to be integrated into a coherent global architecture. Importantly, this strategy does not simply increase the number of inferred interactions; rather, it improves causal identifiability by focusing inference on regions where perturbational information is sufficiently informative. This principle provides a general solution for extracting reliable causal structures from incomplete intervention landscapes.

Beyond reconstructing regulatory networks, SPIDER enables mechanistic interpretation of how causal regulatory architectures govern cellular states and responses. In T2D pancreatic β-cells, SPIDER identified *BACH2* as a central component of a highly interconnected cyclic regulatory module associated with disease-state transition, revealing how feedback organization can contribute to phenotype regulation. In melanoma cells, comparative network reconstruction across immune-related environments demonstrated that tumor cells adapt to external pressures through distinct causal regulatory programs, capturing transitions from basal homeostasis to stress adaptation and immune interaction. In human embryonic stem cells, SPIDER-reconstructed networks supported in silico prediction of perturbation responses excluded during network reconstruction, illustrating the potential of causal regulatory models to guide intervention prioritization. Together, these applications highlight a broader principle: cellular phenotypes are not determined solely by individual regulators, but by their positions and interactions within context-dependent causal architectures.

Several limitations remain to be addressed. First, SPIDER currently relies primarily on single-cell transcriptomic data and does not explicitly integrate additional regulatory layers, including chromatin accessibility, protein activity, or post-translational signaling. Incorporating multimodal molecular information will be important for improving causal resolution and capturing more complete regulatory mechanisms. Second, SPIDER assumes that perturbation effects provide reliable causal information and does not explicitly model perturbation efficiency, incomplete genetic disruption, or off-target effects. Future extensions incorporating perturbation uncertainty models will be important for improving robustness in large-scale experimental screens. Third, although SPIDER substantially improves causal reconstruction under sparse perturbation conditions, its current implementation remains computationally demanding for very large systems, particularly due to dynamic causal modeling components. Developing more efficient optimization strategies, including decoupling distribution learning from dynamic parameter estimation, will be essential for extending the framework to increasingly large perturbation datasets.

Ultimately, SPIDER provides a general framework for reconstructing causal regulatory architectures from sparse perturbational evidence. By bridging perturbation experiments, cyclic causal inference, and predictive modeling, SPIDER moves beyond static network reconstruction toward a mechanistic understanding of how regulatory systems control cellular states and respond to interventions. This capability provides a foundation for future predictive digital cell models and contributes to the broader goal of developing causal, network-guided approaches for biological discovery, therapeutic target identification, and precision intervention.

## Methods

SPIDER is a causal inference framework for reconstructing cyclic regulatory networks from sparse perturbation data and matched unperturbed single-cell profiles. The framework comprises three components: anchoring and search-space construction, local cyclic causal inference, and global network aggregation. Briefly, the causal skeleton derived from unperturbed cells serves as a structural prior that constrains the search space and guides the construction of locally identifiable regulatory neighborhoods. Within these neighborhoods, SPIDER integrates complementary nonlinear and dynamical causal models to infer cyclic regulatory relationships, then combines them via ensemble consensus to reconstruct a coherent global network. The following subsections describe each component in detail.

### Anchoring and search-space construction

SPIDER first constructs a causal structural skeleton from unperturbed single-cell expression profiles to provide a structural prior for subsequent local cyclic causal inference. The skeleton is not treated as the final causal network; instead, it is used to constrain the search space and identify regulatory neighborhoods that are most informative for the observed perturbations. To construct the skeleton efficiently, SPIDER first computes the full gene–gene correlation matrix in a single operation using np.corrcoef, avoiding repeated pairwise calculations. Expression values can optionally be rank-normalized using the Blom approximation to improve the numerical stability of Fisher’s Z-based conditional-independence testing. Rather than exhaustively enumerating all possible conditioning sets, SPIDER derives candidate conditioning variables from the local topology of the initial graph. For each candidate edge, two classes of conditioning sets are considered: shared neighboring nodes for first-order conditioning (*d* = 1) and path-associated node pairs for second-order conditioning (*d* = 2). Because conditional-independence tests for different edges can be evaluated independently, they are distributed across multiple processes using multiprocessing.Pool, substantially reducing the computational cost of skeleton construction.

SPIDER then uses the observed perturbation genes as anchors to define topology-informed local inference spaces. For each perturbation anchor, its first- and second-order neighbors in the structural skeleton are collected as candidate regulatory or response genes. Pooling these neighborhoods concentrates subsequent causal discovery on genes that are structurally proximal to the interventions, thereby avoiding unrestricted search over the full gene space. When the combined candidate neighborhood exceeds the desired size of a local causal inference problem, SPIDER repeatedly samples candidate genes to generate partially overlapping local subsets. Each subset contains the perturbation anchors together with a sampled collection of neighboring candidate genes. This design maintains a sufficiently high proportion of perturbed genes within each subset while limiting the dimensionality of cyclic causal discovery. Repeated sampling further allows individual genes and regulatory relationships to be evaluated across multiple local contexts, providing the basis for subsequent consensus-based network reconstruction.

### Local cyclic causal inference

SPIDER performs cyclic causal discovery independently within each topology-guided local subset. Because single-cell perturbation data can exhibit nonlinear regulatory dependencies, feedback interactions, and stochastic variation, SPIDER therefore combines two complementary steady-state causal models: a nonlinear cyclic structural equation model based on contractive residual normalizing flows and a stochastic dynamical model based on an Ornstein–Uhlenbeck (OU) process. Both explicitly allow cyclic dependencies but characterize regulatory interactions from complementary perspectives.

#### Nonlinear cyclic causal modeling with contractive residual normalizing flows

For a local subset containing *d* genes, let *x* ∈ ℝ*^d^* denote the steady-state expression vector. The regulatory system is represented by the nonlinear cyclic structural equation:

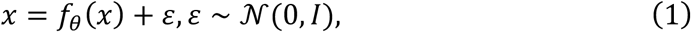

where *f_θ_*(*x*) denotes the nonlinear causal mapping parameterized by a neural network, and *ε* represents exogenous noise. Because the expression state *x* appears on both sides of the structural equation, the model does not require a predefined topological ordering of genes and naturally accommodates reciprocal and higher-order feedback interactions. The observed expression state is instead interpreted as a fixed point of the regulatory system.

To ensure the existence and uniqueness of the fixed point and stabilize optimization, *f_θ_* is constrained to be contractive:

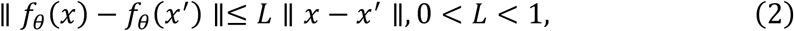

where the constraint is enforced through spectral normalization of the neural-network layers, in the current implementation, the Lipschitz constant is set to (L=0.9).

For the intervention condition (k), a diagonal mask *U_k_* ∈ {0,*^d^*^×*d*^ defines the post-intervention system as:

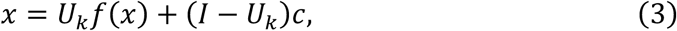

where *c* ∈ ℝ*^d^* is the intervention value vector. For an intervened gene (i), *U_k_*[*i*, *i*] = 0, *removes* its dependence on upstream regulators and thereby encodes the corresponding intervention directly in the structural equation.

#### Stochastic dynamical cyclic causal model

SPIDER additionally models the same local regulatory system from a stochastic dynamical perspective. Let *z_t_* denote the latent gene-expression state at time *t*. Its dynamics are described by an OU process:

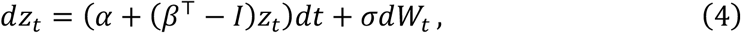

where *α* denotes the basal transcription activity, *β* is the directed regulatory matrix, *I* is the identity matrix, *σ* characterizes stochastic fluctuations, and W_ₜ_ denotes a standard Wiener process. The term *β*^T^ − *I* defines the effective regulatory operator, with *β* encoding directed gene–gene regulation and the identity term representing intrinsic decay. Because *β* is not constrained to be acyclic, the model naturally accommodates feedback regulation.

For a stable system, the OU process converges to a stationary Gaussian distribution. Let Σ denote its steady-state covariance matrix. The regulatory dynamics and equilibrium covariance are linked through the continuous Lyapunov equation:

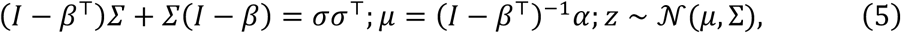

where Σ is solved via the Bartels-Stewart algorithm, which is efficient for high-dimensional symmetric positive definite matrices. This relationship provides a direct mapping between the equilibrium covariance structure of perturbation-response data and the underlying regulatory matrix *β*. The latent-state formulation further allows biological regulatory variation to be distinguished from stochastic and technical variation in the observed measurements. Interventions are incorporated according to the independent causal mechanism (ICM), whereby the mechanism associated with the targeted variable is modified while non-targeted regulatory mechanisms remain unchanged.

Interventions follow the independent causal mechanism principle, such that only the mechanism of the targeted gene is modified while non-targeted mechanisms remain unchanged:

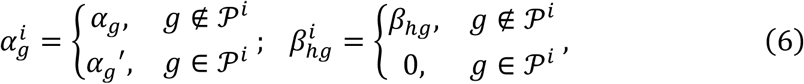

where *P^i^* is the intervention gene set; *α*_g_^′^ (post-intervention basal transcription rate) is 1.5× (activation) or 0.5× (inhibition) of *α*_g_; β^*i*^_*hg*_ = 0 for intervened genes (cutting off regulatory inputs).

For each local subset, the nonlinear structural equation model and OU model receive the same expression profiles and intervention annotations but infer regulatory structure independently. The nonlinear model provides flexibility for capturing complex dependencies, whereas the OU model introduces an explicit dynamical interpretation linking causal interactions to steady-state statistics. The two directed weighted graphs are subsequently integrated at the edge level to obtain an ensemble local causal network for downstream global aggregation.

### Global network aggregation

Local causal graphs inferred from partially overlapping subsets are aggregated to reconstruct the global regulatory network. Because genes and regulatory relationships can appear in multiple subsets, each candidate interaction may be evaluated repeatedly across distinct local perturbation contexts, providing ensemble evidence for its existence, direction, and strength. Within each subset, causal estimates from the two complementary models are first integrated to generate a consensus local graph. The resulting local graphs are then pooled across subsets. Regulatory interactions that receive sufficient support across local reconstructions are retained according to the predefined integration threshold, whereas conflicting edge directions are resolved by a voting-based consensus procedure. The resulting consensus graph defines the final SPIDER regulatory network. This aggregation strategy decouples local causal inference from global network reconstruction. Perturbational information is concentrated within restricted local search spaces to improve causal identifiability, while the structural skeleton provides the topological scaffold for progressively integrating locally inferred relationships into a larger regulatory architecture.

### Model optimization

#### Optimization of the nonlinear cyclic causal model

Unlike traditional iterative causal discovery methods, this module adopts a single-step maximum-likelihood optimization framework that jointly optimizes causal structure and mechanism parameters through reversible residual networks and differentiable modeling. Specifically, the causal structure learning problem is transformed into the following maximum likelihood estimation task, and the parameters are estimated by maximizing the likelihood of the observed data:

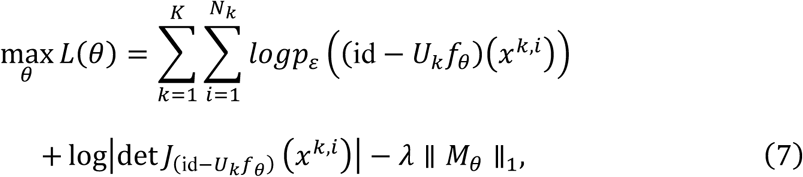

where *θ* collects all trainable parameters for the nonlinear causal mapping *f_θ_* and structural mask *M_θ_* . *K* denotes distinct intervention regimes, *N_k_* the number of single-cell samples under the *k*-th perturbation, and *x^k^*^,*i*^ the *i*-th gene-expression vector. The identity operator id and diagonal intervention mask *U_k_* jointly yield noise residuals *ε* = (id − *U_k_f_θ_*)(***x***): *U_k_* zeroes entries for perturbed variables to exclude them from structural equations, and log *p*_ε_(⋅) computes the log-density of independent Gaussian noise. The logarithmic Jacobian determinant log|*detJ*_(id–U_k_f_θ_)_(*x^k,i^*)| acts as a normalising-flow density correction derived from variable transformation. The regularisation term −*λ*|*M_θ_*|_1_ enforces sparse causal graphs: *M_θ_* uses Gumbel-Softmax reparameterisation for continuous optimisation with zeroed diagonals to avoid self-loops, and *λ* controls sparsity strength. *J* is the Jacobian matrix, used to calculate the volume change under variable transformation.

The logarithmic term of the Jacobian determinant is efficiently calculated through Hutchinson trace estimation and Neumann series expansion to reduce computational complexity, with the specific formula as follows:

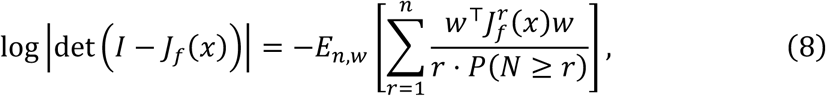

where *I* is the identity matrix, and *J_f_*(*x*) is the Jacobian of *f_θ_* at sample *x*. The random vector *w* enables stochastic trace estimation. Here, we choose *n* ∼ Poi(*N*), a Poisson distribution with *N*, which we treat as a hyperparameter. The weight ℙ(*N* ≥ *r*) eliminates truncation-induced bias and maintains full differentiability for gradient-based training.

#### Optimization of the stochastic dynamical cyclic causal model

Parameters are learned by maximizing the evidence lower bound (ELBO), balancing data fitting, steady-state constraints, and structural sparsity:

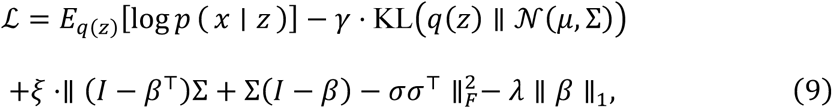

where the terms include reconstruction loss, which fits *z* to *x*; KL divergence, which constrains the latent distribution to a steady state; Lyapunov residual, which strengthens the steady-state constraint; and sparse regularization, which encourages *β* sparsity. The hyperparameters involved are *γ*, *ξ*, *and λ*.

#### Integrated architecture design

To harness the complementary strengths of the two algorithms, we constructed an integrated architecture termed parallel input–independent inference–two-stage fusion, which is designed to produce reliable and biologically plausible outputs. Normalized expression matrices and intervention masks for local gene subsets are synchronously provided to both algorithms to ensure input consistency, while the two algorithms perform causal inference independently. Specifically, contrastive residual normalizing flow inference employs a zero-diagonal Gumbel–Softmax mechanism to learn the sparse mask *M*^′^and uses Hutchinson trace estimation for efficient Jacobian log-likelihood computation, yielding a local causal graph *G*_1_ = (*V*, *E*_1_, *W*_1_) , where *V* denotes the gene set, *E*_1_ represents the inferred causal edges, and *W*_1_ contains the corresponding edge weights ranging from 0 to 1. In parallel, OU stochastic dynamical-system inference optimizes the latent-state parameters *μ_z_* and *σ_z_* through variational inference based on the evidence lower bound and Lyapunov residual, producing a second local causal graph *G*_2_ = (*V*, *E*_2_, *W*_2_). The two independently inferred graphs are subsequently integrated through weighted-average edge fusion, with the coefficient *α* ∈ [0, 1] selected on the validation set by minimizing the validation loss to balance the contributions of the two algorithms. The final causal strength for the directed relationship *i* → *j* is defined as

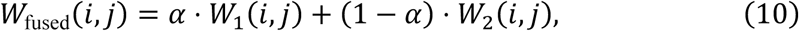

where *W*_fused_(*i*, *j*) is the final causal strength of *i* → *j*.

### Data preprocessing

#### Processing of perturb-seq data from pancreatic islet cells in T2D

Following quality control, 8,789 high-quality single cells were retained for downstream analysis. To reduce the influence of low-information genes and improve computational efficiency, genes with limited expression variation across perturbation conditions were first identified and filtered. Cells were grouped by perturbation condition, and the mean expression of each gene was calculated within each group. Expression values across all perturbation-gene pairs were then used to determine the 5th and 95th percentiles, and 5% of this interval was defined as an adaptive fluctuation threshold. In this dataset, the resulting threshold was 0.0439. Using this criterion, 3,224 low-variability genes were identified, corresponding to 28.14% of all genes and including *DDX20*, *SUV39H*, and *ADGRE5*. For causal network reconstruction, perturbation genes were used as anchors, and their first- and second-order neighbors in the structural skeleton were collected as candidate genes. The final causal skeleton comprised 9 perturbed genes and 376 first- and second-order neighboring genes. Because some perturbation anchors were associated with large candidate neighborhoods, such as *JUND* with 260 neighboring genes, directly inferring cyclic causal relationships over all candidates would substantially increase the dimensionality of local inference. We therefore generated 200 partially overlapping subsets by repeatedly sampling neighboring genes while maintaining the 9 perturbed genes at 50% of the nodes in each subset. A skeleton ratio threshold of 0.0277 was applied to each local subnetwork, and the resulting local causal graphs were integrated by consensus voting to reconstruct a final network containing 1,059 edges.

#### Identification of the T2D core gene set

For focused downstream analysis, 3,000 highly variable genes were selected from the 8,789 high-quality cells using sc.pp.highly_variable_genes. Correlations between the 9 perturbed genes and these highly variable genes were then calculated using the 363 unperturbed control cells. Twenty-five candidate genes showing significant correlations with at least one perturbed gene were retained using the criteria(*Pearson*’*s* |*r*| ≥ 0.3, *p* < 1 × 10^−9^). Together with the 9 perturbed genes, these candidates defined a 34-gene core set, which was extracted from the reconstructed global network for subsequent mechanistic analysis.

#### Preprocessing for GEARS-based perturbation analysis

For GEARS analysis, perturbation conditions were annotated in adata.obs[’condition’], cell-type labels in adata.obs[’cell_type’], and gene symbols in adata.var[’gene_name’]. Raw expression counts were normalized by total-count normalization followed by log1p transformation. The processed control and perturbation profiles were then provided to GEARS to generate predicted post-perturbation transcriptomic profiles.

### Implementation details

#### Hyperparameter settings of SPIDER

SPIDER integrated two complementary cyclic causal inference models, which were optimized independently before local graph fusion. For the nonlinear causal model based on contractive residual flows, we set the batch size to 1,024 and optimized it using Adam. The learning rate (*lr*) was tuned via logarithmic search over [1 × 10^−4^, 1]. Training epochs were fixed at 500 for sufficient convergence. *L*1 regularization *λ_c_* was tuned logarithmically over [1 × 10^−4^, 1 × 10^2^] to control parameter sparsity. The number of iterations used to enforce the Lipschitz constraint, *n_lip_*__*iter*_, was selected from {5, 10, 20}, and the number of hidden layers *n*_ℎ*idden* was chosen from {0, 1, 2, 3}. SELU activation was used for nonlinear architectures, whereas no activation was applied to linear architectures. The lin_logdet option controlled explicit log-determinant computation for linear settings, and dag_input specified whether the input graph was treated as acyclic. The OU stochastic dynamical system-based steady-state causal model used the Adam optimizer with a default *lr* = 1 × 10^−3^. Regularization was implemented using four complementary terms (*L*1, *KL* divergence, spectral, and Lyapunov penalties), with their coefficients tuned via grid search over the following ranges: *scale_kl_* ∈ [0.1, 1] , *scale_l_*_1_ ∈ {0.1,1,10}, *scale_spectral_* ∈ [0, 1], and *scale_lyapunov_* ∈ [0.1, 1]. The batch size was set to 1,024, or 256 for smaller datasets, and training was performed for 20,000 to 50,000 epochs depending on convergence. Stochastic weight averaging, gradient clipping, and data-driven initialization were used to improve optimization stability. Gradient clipping was set to 0.1 by default and increased to 1.0 when required. Early stopping was applied with a patience of 500 epochs and a minimum improvement threshold of 0.01. The observation model supported Normal, Poisson, and Multinomial distributions, with the Multinomial setting used for single-cell data. Self-loops were excluded by fixing the diagonal of the structural mask to zero. All experiments were performed on Ubuntu 22.04.1 LTS using an Intel Xeon Gold 5220 CPU at 2.20 GHz, 64 GB of system memory, and an NVIDIA RTX A5000 GPU.

#### Baseline methods and hyperparameter selection

We compared SPIDER with LLC^14^, NOTEARS^17^, NODAGS-Flow^15^, and Bicycle^16^ using the implementations provided with the Bicycle benchmark. Hyperparameters were optimized using the Ax library, which performs Bayesian optimization over the predefined search spaces. LLC does not require hyperparameter tuning and was therefore trained using the full training dataset. For NOTEARS, the sparsity coefficient *λ* was selected from [1 × 10^−5^, 1 × 10^−4^, 1 × 10^−3^, 1 × 10^−2^, 1 × 10^−1^, 1, 10, 100]. For NODAGS-Flow, *λ_c_* and the learning rate *Lr* were selected from [1 × 10^−4^, 1 × 10^−3^, 1 × 10^−2^, 1 × 10^−1^, 1], the number of hidden layers (n-hidden) from [0,1,2,3], and the functional form from gst-mlp or lin-mlp. For Bicycle, the sparsity penalty *λ* was selected from {0.01, 0.1, 1.0}, with *γ* and *ξ* fixed at 1.0. Parameters not included in the search were set according to the configurations used in the corresponding original studies.For synthetic experiments, models were trained using single-node interventions, whereas interventions involving two or three randomly selected nodes were reserved for validation. For the Perturb-CITE-seq dataset, 10% of intervention samples were randomly assigned to the validation set and the remaining 90% were used for training. Ax evaluated candidate hyperparameter configurations on the corresponding validation set, and the configuration achieving the best validation performance was used for the reported results.

### Evaluation

#### Causal structure reconstruction metrics

The algorithm’s performance in identifying causal structures is quantified using three core metrics: AUPRC, AUROC, and F1-score. For a directed candidate pair *i* ≠ *j*, a predicted edge was defined as a true-positive (TP) if the identical ordered pair existed in the reference graph, a false-positive (FP) otherwise, and a false negative (FN) when a reference ordered pair was not recovered by prediction. A reversed edge was counted as one FP together with one FN. Self–loops were excluded from all calculations. AUPRC and AUROC were computed from continuous edge scores over all ordered gene pairs (excluding self–loops). The F1–score was obtained after edge–threshold selection performed exclusively on validation–set data. Each metric is calculated as follows:

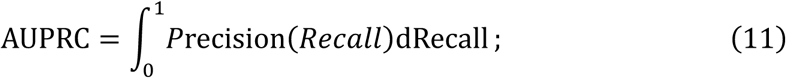

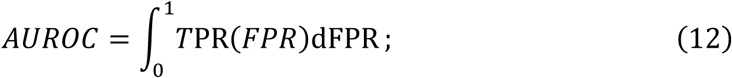

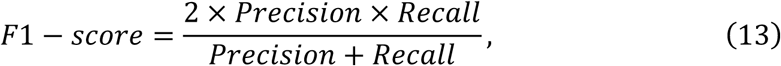

where 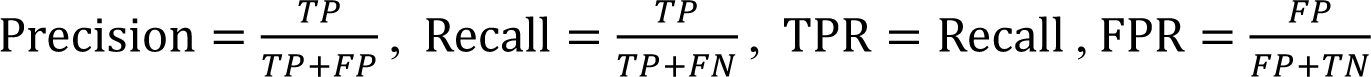. AUPRC focuses on prediction accuracy in scenarios with positive-negative sample imbalance; AUROC reflects the algorithm’s overall ability to distinguish between causal and non-causal relationships; and the F1-score balances precision and recall. Together, these three metrics quantify the comprehensive performance of causal structure recovery.

#### Differential expression analysis

Differential expression between perturbation and corresponding control cells was assessed using the Wilcoxon rank-sum test. The test results were corrected using the Benjamini-Hochberg method (to control the false discovery rate, FDR), with an FDR threshold set at <0.05, to identify ’true significantly DEGs’. The DES metrics were calculated for each perturbation, with the selection thresholds for DEGs set at |log_2_ fold change| > 0.58 and adjusted p-value < 0.05 for each perturbation.

#### Differential expression score

To evaluate network reliability using the DES, we first defined two key gene sets for each perturbed gene k in the network. The predicted differential gene set ( *G_k_*_,*pred*_), consisting of direct downstream genes of k with ’egulatory strength scores’, where the top N highest-scoring genes were prioritized to avoid interference from weak connections; and the ground truth differential gene set (*G_k_*_,*true*_), which were DEGs from single-cell sequencing data of perturbed gene k, filtered by the Wilcoxon rank-sum test and Benjamini-Hochberg correction (FDR < 0.05).

The DES score for each single-perturbation network was calculated in two scenarios based on the number of predicted genes (*n_k_*_,*pred*_) and ground truth genes (*n_k_*_,*true*_):

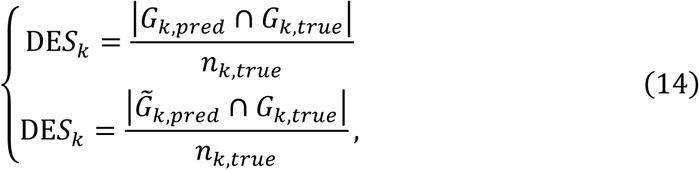

where *n_k_*_,*pred*_ ≤ *n_k_*_,*true*_ , the overlap ratio is directly calculated. When *n_k_*_,*pred*_ > *n_k_*_,*true*_, the predicted set is refined in advance by picking out the *n_k_*_,*true*_ genes with the highest strength values to build the refined set *G̃ _k,pred_*, after which the overlap ratio is determined.

Higher regulatory strength genes are more likely to induce expression changes and avoid low scores from weak connections. The overall network reliability score was the average of all DE*S_k_* values, given by:

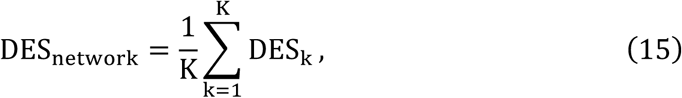

where K is the total number of perturbed genes in the network, network reliability was interpreted based on DE*S_net_*_w*ork*_ : DE*S_net_*_w*ork*_ ∈ [0.8,1.0] indicates extremely high reliability consistent with experimental results; DE*S_net_*_w*ork*_ ∈ [0.5,0.8) indicates moderate reliability requiring optimization of regulatory relationship screening thresholds;DE*S_net_*_w*ork*_ < 0.5 indicates low reliability requiring re-evaluation of the causal inference algorithm or input data quality.

#### GEARS-based evaluation of *BACH2* perturbation and cell-state transition

The transcriptional response to *BACH2* perturbation was independently evaluated using GEARS. Model parameters followed the original GEARS implementation. After preprocessing as described above, GEARS was trained using the T2D perturbation dataset and used to generate predicted expression profiles following *BACH2* perturbation. To evaluate state transitions, the three datasets were merged and subjected to joint PCA analysis: (1) predicted *BACH2*-perturbed T2D cells, (2) unperturbed T2D control cells, and (3) unperturbed ND control cells. This ND pancreatic islet cell perturbation dataset profiles perturbations of 16 key regulatory factors, including *AFF3*, *BACH2*, *BNC2*, *CUX2*, *EBF1*, *EBFP*, *FOXO1*, *GAS7*, *MYT1L*, *NFATC3*, *RARB*, *RFX7*, *TCF4*, *TSHZ2*, *ZNF385D*, *ZRANB3*. Following standard quality control and gene filtering, we retained 11,167 high-quality single-cell profiles with 2,213 unperturbed control cells. First, all gene expression profiles were standardized using sklearn.preprocessing.StandardScaler to a distribution with a mean of zero and a variance of one. PCA analysis was performed using the sklearn. decomposition.PCA module with the following parameter settings: n_components=2 (retaining the first two principal components), svd_solver=’auto’ (automatically selecting the optimal solver based on data scale), random_state=42 (ensuring result reproducibility), and whiten=False (preserving relative variances in the principal component space). This reduces the dimensionality to PC1 and PC2, allowing for direct visualization of these three cell populations in the shared space.

## Data availability

The inferred perturbation effects of bone marrow-derived dendritic cells (BMDCs) used as ground truth in this paper can be found in Supplementary Table S3 of the 2016 paper by Dixit et al. The Perturb-seq data used in this paper are available on the Single Cell Portal at https://singlecell.broadinstitute.org/single_cell/study/SCP24/perturb-seq. The inferred gene regulatory networks (ground truth) and CROP-seq data for the brain organoid perturbation sequence dataset used in this paper are available at https://zenodo.org/records/5242913. The *BACH2* knockout-reversal T2D disease state perturbation dataset used in this paper is available at http://www.perturbase.cn/repository/89, whilst the raw data for the differential expression analysis of *BACH2* loop genes can be downloaded from the publicly accessible GEO (Gene Expression Comprehensive Database) dataset via the following accession number: GSE98887. The ND islet cells perturbation dataset used in this paper is available at http://www.perturbase.cn/repository/13. The melanoma Perturb-CITE-seq dataset used in this paper is available on the Single Cell Portal at https://singlecell.broadinstitute.org/single_cell/study/SCP1064/perturb-seq. The H1 cell line perturbation data used in this paper originate from the Virtual Cell Competition (2025, organized by the Arc Institute)(https://virtualcellchallenge.org/datasets); as these data have been taken down following the competition, they are no longer publicly available. The original files were legally downloaded and retained by the authors during the competition in accordance with the rules. The CRISPRa gene perturbation dataset (Norman) used in this paper is available at https://zenodo.org/records/7041849. This study did not generate any new clinical or sequencing data.

## Code availability

The SPIDER implementation is available at https://github.com/luhaonan64-beep/SPIDER.git

## Acknowledgments

This project was supported by funding from the National Natural Science Foundation of China (No.62372210), the Natural Science Foundation of Jilin Province (No.20240101025JJ), and the Scientific Research Innovation Project for Doctoral Students of the Jilin Provincial Department of Education (No. JJKH20250123BS).

## Author Contributions

H.S. conceived of and supervised the study, and provided the analytical guidance. H.L. implemented the algorithm with assistance from X.Z. and H.L. H.L. generated the figures with input from Y.W. and C.Y. Y.L., L.F., L.Z. and Y.Z. analyzed data. H.S., X.S., X.F. and H.L. wrote the paper with the input from all authors. All authors reviewed and approved the final version of the paper.

## Supplementary information

**Supplementary Note 1: Generation paradigms for synthetic data.**

**Supplementary Note 2: Perturbation density setup and experimental reproducibility.**

**Supplementary Note 3: Feedback cycle-specific synthetic benchmark construction.**

**Supplementary Note 4: Literature supporting the reciprocal regulatory relationships within the *GRIN2B*→*DEK*→*TMSB10*→*ACVR2A*→*GRIN2B* cycle.**

**Supplementary Note 5: SPIDER enables reconstruction of large regulatory networks from sparse perturbation data on the Norman dataset.**

**Supplementary Note 6: Further network reconstruction of SPIDER using the Norman dataset.**

**Supplementary Note 7: Literature supporting the reciprocal regulatory relationships within the *BACH2*→*MAFA*→*GAD2*→*INS*→*SAMD11*→*BACH2* cycle.**

**Supplementary Note 8: Literature support for the *CCNA2*→*HLA-B*→*NT5E*→*CD59*→*CKS1B*→*CTSB*→*CCNA2* circuit in the control group.**

**Supplementary Note 9: Literature support for the *EIF4A1*→*NOLC1*→*SINHCAF*→*CKS1B*→*HMGB1*→*H2AFZF*→*EIF4A1* circuit in the IFN-γ group.**

**Supplementary Note 10: Literature support for the *PRSS3*→*STAT1*→*CDKN2B*→ *SNRPE*→*HLA-A*→*TIMP1*→*PRSS3* circuit in the co-culture group.**

**Supplementary Note 11: hESCs Perturb-seq data preprocessing.**

**Supplementary Note 12: Literature supporting the reciprocal regulatory relationships within the *AKT2*→*TSCL*→*mTORC1*→*S6K1*→*AKT2* cycle.**

**Supplementary Note 13: Literature supporting the reciprocal regulatory relationships within the *AKT2*→*P21*→*CDK2*→*E2F1*→*AKT2* cycle.**

**Supplementary Note 14: Literature supporting the reciprocal regulatory relationships within the *AKT2*→*YAP*→*TEAD*→*CTGF*→*AKT2* cycle.**

**Supplementary Fig. 1 The performance of the cyclic causal algorithm under different perturbation ratios**. **a**, The results of a performance comparison between Bicycle and NODAGS algorithms conducted under nonlinear scenarios with 50 and 100 nodes, in terms of average AUPRC and F1 scores across different intervention ratios. **b**, The results of a performance comparison between Bicycle and NODAGS algorithms conducted under linear scenarios with 50 and 100 nodes, in terms of average AUPRC and F1 scores across different intervention ratios. For all the performance metrics presented, the values are shown as the average of five experimental results.

**Supplementary Fig. 2 The performance of SPIDER and the baseline algorithms on synthetic datasets defined by a linear function**. **a**, The average AUPRC performance of different algorithms across different data scales. **b**, The average AUROC performance of different algorithms across different data scales. **c**, The average F1 score performance of different algorithms across different data scales. For all line charts, the data is represented as averages.

**Supplementary Fig. 3 Validation of SPIDER’s scalability on the Norman dataset for causal network reconstruction under sparse perturbation. a,** Schematic workflow to generate high-quality full perturbation benchmark data from erythrocytes. **b,** Ground-truth network reconstructed by SPIDER from 78 full perturbations. The lower panel shows the network reconstructed from only 20 perturbed genes; edges consistent with the ground-truth network are highlighted, and the box outlines the erythroid differentiation regulatory pathway.

**Supplementary Fig. 4 Extended causal–network analysis using expanded gene sets on the Norman dataset. a,** A network reconstructed by expanding the 105 perturbation genes from the raw data. **Topological centrality analyses**: **b,** The top 20 genes in the reconstructed network from (a), sorted by out-degree/in-degree. **Proportion of participating cycles analyses: c,** A cyclic module from the reconstructed network in (a), with a box highlighting an erythrocyte differentiation pathway. **d,** The top 10 genes in (c), sorted by the proportion of participating cycles, identifying key feedback regulators (*KLF1*, *RANBP1*).

**Supplementary Fig. 5 Network analysis of an expanded Perturb-seq dataset from pancreatic islet cells in T2D**. **a**, The resulting network, in which the purple nodes represent genes targeted for analysis. **b**, The top 10 genes with high out-degree, in-degree, and total degree in the network.

Supplementary Fig. 6 Validation of the *BACH2*→*MAFA*→*GAD2*→*INS*→*SAMD11*→*BACH2* feedback circuit in human islet scRNA-seq data (GSE98887). **a**, The heatmap displays the partial correlation coefficients of *BACH2*, *MAFA*, *GAD2*, *INS*, and *SAMD11* after controlling for the effects of the remaining genes, reflecting the net linear relationships among the genes. Red and blue represent positive and negative correlations, respectively; *** indicates p < 0.001. **b**, Wilcoxon rank-sum analysis identified significant expression changes in *GAD2*, *SAMD11* and *INS* in T2D relative to controls, whereas *BACH2* and *MAFA* exhibited no transcriptional differences. The findings support hierarchical transcriptional regulation with invariant master regulators and remodeled downstream genes.

**Supplementary Fig. 7 The analysis of DEGs between the perturbed group and the unperturbed group under each condition**. **a**, In the IFN group, DEGs were highly concentrated in the *IFN-γ–JAK/STAT* pathway (*STAT1*, *JAK1*, *JAK2*, *IFNGR2*, *IFNGR1*, all with gene_count > 150). Genes in this pathway correlate with melanoma immune checkpoint inhibitor response and resistanc^54^. **b**, Co-culture samples harboured fewer *JAK/STAT*-related DEGs (gene count 100-130). Transcriptional changes involved antigen presentation and immune evasion, revealing more complex tumour-immune transcriptional feature^41^. **c**, Control DEGs centred on *CDKN1A* and *PTMA*, governing cell cycle and metabolism. Basal tumour transcription prioritises cellular homeostasis with minimal immune pathway activation in the absence of immune stimulatio^55^. All datasets were normalised and analysed with the Wilcoxon rank-sum test. DEGs were screened by thresholds of p < 0.05 and |log₂FC| > 1. Genomes were ranked by total DEG counts, and the top 20 genomes are displayed.

**Supplementary Fig. 8 Shared gene identification across three experimental conditions**. **a**, 10,288 unperturbed IFN group samples: significantly correlated genes (r=0.3) combined with perturbed genes yielded 364 genes. **b**, 7,556 unperturbed co-culture group samples: significantly correlated genes (r=0.3) combined with perturbed genes yielded 370 genes. **c**, 4,963 unperturbed control group samples: significantly correlated genes (r=0.4) combined with perturbed genes yielded 294 genes. **d**, The intersection of the three groups’ gene unions gave 273 common genes. After quality control, Pearson correlations between perturbed genes and 3,000 highly variable genes in each unperturbed group were calculated. Common genes were used to construct causal skeletons via conditional independence in unperturbed groups under different conditions. Each group was split into 16 subsets; edge retention ratios (IFN: 0.0261, co-culture: 0.0256, control: 0.0331) served as subset thresholds, with results integrated into a complete gene causal regulatory network.

**Supplementary Fig. 9 In-degree and out-degree distributions of genes in regulatory networks under three experimental conditions**. The horizontal axis indicates degree values; dot size corresponds to the magnitude of the degree, and genes are arranged in descending order of the matched degree within each group.

**Supplementary Figs. 10, 11, and 12 Circular modules retrieved from gene regulatory networks across three experimental conditions**. **In the IFN group**, *H2AFZ* occupied 42.77% of the circular module and functioned with *NOLC1* and *HMGB1* to construct a chromatin regulation-stress homeostasis cycle. *H2AFZ* facilitates chromatin accessibility and persistent stress gene expression following IFN-γ treatment^56^. *HLA-A* was the dominant hub accounting for 31.71% **in the Co-culture group**; *HLA-B*, *HLA-E*, *ANLN* and *TPX2* formed an immune recognition–structural adaptation module, supporting bidirectional crosstalk between antigen presentation and tumour structural remodelling during tumour–immune communication^57–59^. **The Control group** was mainly composed of *CTSB* (44.62%), *SGO2* and *HLA-B*. These genes control basal metabolism and cell division with limited immune functions, leading to scattered network organisation without external stimulation^55^. The three networks displayed specialised functions of basal homeostasis, stress regulation and immune interaction. The matching between module composition and gene biological functions verified network architecture validity and computational inference reliability.

**Supplementary Fig. 13 Analysis of the correlation between the degree distribution of perturbation genes and DES**. **a**, Correlation between node degree in the global causal network and DES for 15 unseen perturbed genes. Pearson correlation analysis reveals no significant linear association (r=0.226, p=0.417), demonstrating that prediction performance is independent of network connectivity. **b**, Node degree distribution of the 15 perturbed genes, spanning a wide range from 32 (*STAT1*) to 1814 (*PRDM14*), demonstrating representative coverage of high- and low-connectivity nodes in the network.

