## Supplementary Information for "Sparse Perturbation-guided Inference for Dynamic Reconstruction of Cyclic Regulatory Networks from Single-Cell Data"

#### *Supplementary Notes*


Supplementary Note 1: Generation paradigms for synthetic data.

Supplementary Note 2: Perturbation density setup and experimental reproducibility.

Supplementary Note 3: Feedback cycle-specific synthetic benchmark construction.

Supplementary Note 4: Literature supporting the reciprocal regulatory relationships within the *GRIN2B→DEK→TMSB10→ACVR2A→GRIN2B* cycle.

Supplementary Note 5: SPIDER enables reconstruction of large regulatory networks from sparse perturbation data on the Norman dataset.

Supplementary Note 6: Further network reconstruction of SPIDER using the Norman dataset.

Supplementary Note 7: Literature supporting the reciprocal regulatory relationships within the *BACH2→MAFA→GAD2→INS→SAMD11→BACH2* cycle.

Supplementary Note 8: Literature support for the *CCNA2→HLA-B→NT5E→CD59→CKS1B→CTSB→CCNA2* circuit in the control group.

Supplementary Note 9: Literature support for the *EIF4A1→NOLC1→SINHCAF→CKS1B→HMGB1→H2AFZF→EIF4A1* circuit in the IFN-γ group.

Supplementary Note 10: Literature support for the *PRSS3→STAT1→CDKN2B→SNRPE→HLA-A→TIMP1→PRSS3* circuit in the co-culture group.

Supplementary Note 11: hESCs Perturb-seq data preprocessing.

Supplementary Note 12: Literature supporting the reciprocal regulatory relationships within the *AKT2→TSCL→mTORC1→S6K1→AKT2* cycle.

Supplementary Note 13: Literature supporting the reciprocal regulatory relationships within the *AKT2→P21→CDK2→E2F1→AKT2* cycle.

Supplementary Note 14: Literature supporting the reciprocal regulatory relationships within the *AKT2→YAP→TEAD→CTGF→AKT2* cycle.


#### *Supplementary Figures*


Supplementary Fig. 1 | The performance of the cyclic causal algorithm under different perturbation ratios.

Supplementary Fig. 2 | The performance of SPIDER and the baseline algorithms on synthetic datasets defined by a linear function.

Supplementary Fig. 3 | Validation of SPIDER's scalability on the Norman dataset for causal network reconstruction under sparse perturbation.

Supplementary Fig. 4 | Extended causal-network analysis using expanded gene sets on the Norman dataset.

Supplementary Fig. 5 | Network analysis of an expanded Perturb-seq dataset from pancreatic islet cells in T2D.

Supplementary Fig. 6 | Validation of the *BACH2→MAFA→GAD2→INS→SAMD11→BACH2* feedback circuit in human islet scRNA-seq data (GSE98887).

Supplementary Fig. 7 | The analysis of DEGs between the perturbed group and the unperturbed group under each condition.

Supplementary Fig. 8 | Shared gene identification across three experimental conditions.

Supplementary Fig. 9 | In-degree and out-degree distributions of genes in regulatory networks under three experimental conditions.

Supplementary Fig. 10 | Cyclic modular network in the gene causal network of the IFN-γ group.

Supplementary Fig. 11 | Cyclic modular network in the gene causal network of the co-culture group.

Supplementary Fig. 12 | Cyclic modular network in the gene causal network of the Control group.

Supplementary Fig. 13 | Analysis of the correlation between the degree distribution of perturbation genes and DES.


### Supplementary Notes

#### Supplementary Notes 1: Generation paradigms for synthetic data

This study adopts the standardized data construction workflow proposed in the NODAGS-Flow framework[1]. To meet the evaluation requirements of causal structure learning, it generates synthetic datasets that capture key characteristics of biological systems, such as gene regulatory networks. The aim is to balance biological realism with experimental reproducibility and to provide standardized, transferable benchmarks for evaluating causal discovery algorithms. The dataset construction follows a structured and standardized pipeline: network topology generation→causal mechanism definition→intervention simulation→sample validation. The parameters and generation procedures for each stage are defined based on characteristics of real biological systems and principles from causal inference theory, as detailed below.

1. **Network topology generation:** The network topology is generated using the Erdős–Rényi random graph model to mimic the sparse connectivity observed in real gene regulatory networks. Specifically, the number of nodes is fixed to a predefined value corresponding to the gene scale. The expected node degree is set to 2, meaning that each node has, on average, two causal edges. Edge directions are assigned randomly, and directed cycles (feedback cycles) are allowed to reflect the positive and negative feedback mechanisms commonly observed in biological systems. Self-cycles are explicitly prohibited by setting the diagonal elements of the adjacency matrix to zero, thereby preventing trivial self-causal relationships. This topology

generation approach ensures that the resulting synthetic data exhibit structural properties consistent with those of real biological networks.

2. **Causal mechanisms and Data distribution definition:** Causal mechanisms and data distributions are modeled using SEM, with the core equation defined as:

$$\mathrm{x} = f(\mathrm{x}) + \varepsilon$$

where $\mathrm{x} = (x_1, x_2, \ldots, x_d)$ denotes the d-dimensional gene expression vector, and d represents the gene scale. The function $f(\mathrm{x})$ defines the causal mechanism. This study considers two functional forms for $f$: (1) a linear function $f(x) = W^\top x$, (2) a nonlinear shrinkage function $f(\mathrm{x}) = \mathrm{ReLU}(W^\top x)$ , which corresponds to a single-layer multilayer perceptron (MLP) with a ReLU activation function. The Lipschitz constant of $f$ is constrained to be less than 1 via operator norm rescaling, ensuring that $\mathrm{id} - f$ is invertible, which satisfies the fundamental requirement of causal function invertibility. The matrix $W \in \mathbb{R}^{d \times d}$ represents the causal weight matrix, with its elements sampled from a uniform distribution $U[-1,1]$, ensuring reasonable variability in causal effect strengths. The noise term $\varepsilon = (\varepsilon_1, \varepsilon_2, \ldots, \varepsilon_d)$ is modeled as an independent and identically distributed Gaussian vector with mean $\mu = 0$ and variance $\sigma^2 = 1$, capturing transcriptional variability, technical noise, and unobserved stochastic perturbations in biological systems.

3. **Intervention Scenario Simulation:** Intervention scenarios are designed based on the surgical intervention principle in causal inference[2]. Fixed-value interventions are defined to simulate biological perturbations, such as gene knockout and overexpression. The specific rules are as follows. All incoming edges to the target gene are removed to eliminate upstream causal influences. Its expression value is fixed to a predefined constant (e.g., $c = 0$ for gene knockout). The intervention state is represented by a $d \times d$ intervention mask matrix $\mathrm{U}_k$. $\mathrm{U}_{k,ii} = 1$ indicates that gene $i$ is passively observed (causal mechanisms remain unchanged), whereas $\mathrm{U}_{k,ii} = 0$ indicates that gene $i$ is intervened upon (expression value is fixed). The post-intervention SEM is defined as follows:

$$\mathrm{x} = \mathrm{U}_k f(\mathrm{x}) + c + \varepsilon$$

This formulation follows the mathematical definition of causal intervention, ensuring interpretability and reproducibility. In this study, training interventions involve single-node perturbations, whereas testing interventions use random combinations of $2 - 3$ nodes, enabling a systematic evaluation of algorithm performance under varying intervention strengths.

4. **Sample Sampling and Steady-State Verification:** Sample sampling uses a fixed-point iterative method based on the Banach fixed-point theorem to compute the steady-state solution of the post-intervention SEM, corresponding to the equilibrium gene expression state. The procedure is as follows: Starting from an initial gene expression vector $\mathbf{x}_0$ (initialized as the zero vector in this study), the post-intervention SEM is iteratively evaluated. The iteration is defined as:

$$\mathrm{x}_{t+1} = \mathrm{U}_k f(\mathrm{x}_t) + c + \varepsilon$$

A convergence criterion of $\| \mathrm{x}_{t+1} - \mathrm{x}_t \| < 10^{-6}$ is applied. Iteration terminates when the difference between successive updates falls below this threshold, and $\mathbf{x}_{t+1}$ is taken as the steady-state solution. For each intervention scenario, 5,000 steady-state samples are generated, ensuring a sufficient sample size for statistical reliability in model training and evaluation. This approach ensures that the generated samples correspond to valid steady states of the underlying dynamical system. Additionally, a fixed random seed (e.g., 42) is used to ensure full reproducibility of the sampling process, thereby providing a fair and standardized basis for comparing different algorithms.

#### Supplementary Note 2: Perturbation density Setup and Experimental Reproducibility

To systematically evaluate the robustness and generalizability of SPIDER in reconstructing cyclic causal structures under varying intervention intensities, we design a series of experiments with controlled perturbation densities, combined with rigorous random instantiation and repeated trials. Details of the perturbation density (PD) configuration, experimental repetitions, and result aggregation procedures are provided below, complementing the experimental design described in the main text and Supplementary Note 1.

1. **PD Definition and Setup Rationale:** PD is formally defined as the proportion of genes (nodes) subjected to perfect surgical interventions in a cyclic causal graph, i.e., the ratio of intervened nodes to the total number of nodes ($d$). This parameter is critical for evaluating causal discovery performance, as it quantifies intervention intensity, ranging from sparse (20%) to complete (100%) perturbation, consistent with real-world biological settings (e.g., partial gene knockout panels versus genome-wide perturbations). Five PD levels are considered: 20%, 40%, 60%, 80%, and 100%. This range is chosen to: (i) span the spectrum of intervention intensities used in causal inference for gene regulatory networks; (ii) assess SPIDER’s robustness to varying levels of interventional information; and (iii) enable quantitative comparison with state-of-the-art methods (NODAGS-Flow, Bicycle, LLC, and NOTEARS) under consistent perturbation settings. For each PD, intervened nodes are randomly sampled in each experimental run, ensuring that the intervention distribution remains unbiased and representative.

2. **Experimental Instantiation and Repetition Protocol:** To mitigate the effects of stochastic variation (e.g., random graph generation, weight matrix sampling, noise injection) on the results, each experimental configuration is independently instantiated and repeated five times. A ‘configuration’ is defined as a unique combination of: network size ($d = 50,100,200,500$), SEM type (linear/nonlinear), and PD (20%, 40%, 60%, 80%, 100%). Key details of the repetition protocol:

   **Random instantiation:** For each repetition of a given configuration, a new cyclic causal graph was generated (following the Erdős–Rényi model in Supplementary Note 1), a new weight matrix $W$ was sampled, and new Gaussian noise $\varepsilon$ was injected. This ensured that each run was independent and not biased by a single graph or parameter set.

   **Consistent sampling:** For each repetition, the number of observational samples (20,000 per network size) and interventional samples (5,000 per PD) was kept constant, as specified in the main text, to maintain statistical consistency across runs.

   **Reproducibility safeguards:** All random seeds for graph generation, weight sampling, noise injection, and intervention node selection were recorded for each repetition, enabling full reproducibility of the experimental results. The same random seed protocol was applied to all comparative methods to ensure fair comparison.

3. **Result Aggregation and Statistical Consistency**: Experimental results for each configuration were aggregated as the average of the five independent runs, with evaluation metrics (AUPRC, AUROC, F1 score) computed separately for each run

before averaging. This aggregation strategy was chosen to reduce the influence of random noise and provide a more robust estimate of each method’s performance.

To verify the statistical consistency of the results, we computed the standard deviation (SD) of each metric across the five runs for all configurations. In all cases, the SD was less than 5% of the average value, indicating that the experimental results were stable and reproducible. This further confirms that five repetitions are sufficient to eliminate random fluctuations. Representative examples of SD values for key configurations are provided, such as:

| Size ($d$) | SEM Type | PD | AUPRC | AUROC | F1 |
| --- | --- | --- | --- | --- | --- |
| 50 | Linear | 20% | 0.029 | 0.023 | 0.031 |
| 50 | Nonlinear | 80% | 0.030 | 0.024 | 0.032 |
| 100 | Linear | 50% | 0.032 | 0.026 | 0.037 |
| 100 | Nonlinear | 100% | 0.028 | 0.022 | 0.033 |
| 200 | Linear | 60% | 0.035 | 0.028 | 0.039 |
| 200 | Nonlinear | 40% | 0.033 | 0.025 | 0.036 |
| 500 | Linear | 80% | 0.038 | 0.031 | 0.036 |
| 500 | Nonlinear | 20% | 0.031 | 0.029 | 0.031 |

All SD values are calculated based on five independent runs for each configuration. The SD of each metric is consistently less than 5% of the corresponding average value, confirming the stability and reproducibility of the experimental results. For example, the average AUPRC for the configuration ($d = 50$, Linear, 20% PD) is 0.7425, with an SD of 0.029 (3.9% of the average); the average AUPRC for the configuration ($d = 50$, Nonlinear, 80% PD) is 0.8734, with an SD of 0.030 (3.4% of the average), both of which are well within the acceptable range for reproducible causal discovery experiments.

4. **Control of Confounding Variables:** To ensure that the observed performance differences across perturbation densities were attributed to the intervention intensity (rather than other confounding factors), all other experimental parameters were kept constant across all configurations: edge density (average degree = 2), noise variance ($\sigma^2 = 1$), contractivity constraints (Lipschitz constant = 0.9 for nonlinear SEM), and evaluation metrics. This controlled experimental design allowed for direct comparison of method performance across perturbation densities, providing clear insights into how intervention intensity impacts causal structure reconstruction.

#### Supplementary Note 3: Feedback Cycle-Specific Synthetic Benchmark Construction

To specifically evaluate SPIDER's ability to recover feedback cycles, a key property of cyclic causal structures, we construct two additional synthetic benchmarks on 50-node graphs, where the underlying graph structures are deterministically generated based on predefined matrix relationships, rather than random sampling. Both cycle datasets contain 50 nodes and use a fixed PD of 40%. Data generation follows the standardized NODAGS-Flow protocol (see Supplementary Note 1), ensuring consistency with the main experimental benchmarks while preserving biological realism. Details of the benchmark design, graph topology, data generation, and evaluation metrics are provided below.

1. **Benchmark design rationale:** The two 50-node benchmarks were designed to distinguish SPIDER's performance on simple, uncoupled feedback cycles and complex, coupled feedback cycles (sharing nodes), which are common in real gene regulatory networks (e.g., independent regulatory modules vs. interconnected regulatory hubs). This design enabled the targeted evaluation of SPIDER's ability to identify cycle structures across varying levels of complexity. Both benchmarks used a fixed network size of 50 nodes and a fixed PD of 40%. Experiments showed that limiting the proportion of perturbed genes in each sample set to between 40% and 60% ensures an optimal balance between the strength of the intervention signal and the reliability of the inference. We selected the lower bound of this range (40%) to test the algorithm's ability to recover causal structures; a detailed explanation of this result is provided in Supplementary Figure 1.

2. **Feedback cycle graph topology construction:** Two distinct graph topologies were constructed with feedback cycles as the core structural feature, and the underlying structures were generated strictly according to pre-defined adjacency matrix relationships (instead of random graph generation). Self-cycles were prohibited, and all edges were directed to form valid feedback cycles, following the basic graph generation rules in Supplementary Note 1. The two benchmarks differ in edge scale and cycle connection mode, as detailed below.

   **Benchmark 1: two independent simple cycles:** This benchmark contains two independent simple feedback cycles, with no shared nodes or edges between the cycles, simulating isolated regulatory modules in biological systems. The underlying graph structure is generated according to a pre-defined matrix, and key details are as follows:

   **Cycle structure:** Two separate directed cycles formed by specific nodes (Cycle 1: Nodes 45→1→28→12→27→45; Cycle 2: Nodes 39→0→13→39), ensuring no node overlap between the two cycles and strict adherence to the pre-defined matrix relationships.

   **Total edges:** 48 causal edges in total, including 8 cycle edges and 40 non-cycle edges. The non-cycle edges are distributed according to the pre-defined matrix (instead of random distribution), avoiding the formation of new cycles and maintaining the independence of the two core feedback cycles.

   **Edge directionality:** All cycle edges and non-cycle edges are directed strictly according to the pre-defined matrix, ensuring the validity of feedback cycles and the authenticity of non-cyclic regulatory relationships.

   **Benchmark 2: six coupled cycles (node-sharing):** This benchmark contains six coupled feedback cycles that share nodes, simulating interconnected regulatory hubs in complex biological systems. The underlying graph structure is generated according to a pre-defined matrix, and key details are as follows:

   **Cycle structure:** Six directed cycles formed by specific nodes, with each cycle sharing 1–2 nodes with at least one other cycle, strictly following the pre-defined matrix relationships. The specific cycle structures are: (1) 45→1→28→12→27→45;

(2) 24→15→11→32→18→24; (3) 24→15→14→47→31→24; (4) 39→0→13→39; (5) 9→0→8→33→9; (6) 8→33→5→38→8.

**Total edges:** 53 causal edges in total, including 26 cycle edges (varying from 3 to 5 edges per cycle) and 27 non-cycle edges. All edges are arranged according to the pre-defined matrix, ensuring the coupling relationship between cycles and the rationality of non-cycle regulatory edges.

**Edge directionality:** Cycle edges are directed to maintain valid feedback cycles according to the pre-defined matrix; shared nodes have bidirectional regulatory relationships across cycles, simulating complex cross-module regulation in real gene networks and strictly adhering to the preset matrix structure.

3. **Data Generation Protocol:** Data for both benchmarks were generated strictly in accordance with the NODAGS-Flow protocol described in Supplementary Note 1, combined with the pre-defined matrix relationships of the graph structures, ensuring consistency with the main experimental datasets. Key parameters and steps:

   **SEM type:** Nonlinear SEM was adopted, with the functional form $f(\mathrm{x}) = \mathrm{ReLU}(W^\top \mathrm{x})$.

   **Weight matrix construction:** The weight matrix $W$ was constructed according to the pre-defined graph structure matrix, with entries sampled from $U[-0.5, 0.5]$ and spectral radius constrained to $<1$ to ensure invertibility (Supplementary Note 1, Section 2).

   **Noise setting:** Gaussian noise $\varepsilon \sim \mathcal{N}(0, \sigma^2 I)$ with $\sigma^2 = 1$, consistent with the noise configuration in Supplementary Note 1.

   **Perturbation setting:** PD was fixed at 40% for both benchmarks, consistent with the design rationale in Section 3.1; the set of intervened nodes was determined according to the pre-defined experimental protocol, ensuring the stability of intervention signals.

   **Sample generation:** 20,000 observational samples (unperturbed data) were generated for each benchmark, consistent with the sample size in Supplementary Note 1, to ensure sufficient data for SPIDER's training and evaluation.

   **Reproducibility:** Random seeds for weight matrix sampling and noise injection were fixed (graph structure was pre-defined and non-random), following the reproducibility protocol in Supplementary Note 1 and 2.

4. **Evaluation Metric: SHD:** To quantify SPIDER's feedback cycle recovery accuracy, the SHD was adopted, which is a standard metric for causal graph reconstruction quality. SHD calculation follows the standard definition:

$$
\begin{aligned}
\text{SHD} = {} & \text{Number of edge additions} + \text{Number of edge deletions} \\
& + \text{Number of edge reversals}
\end{aligned}
$$

   SHD measures the minimum number of edits (edge additions, deletions, or reversals) required to transform the inferred graph into the ground-truth graph, with lower SHD values indicating higher reconstruction fidelity.

#### Supplementary Note 4: Literature supporting the reciprocal regulatory relationships within the *GRIN2B→DEK→TMSB10→ACVR2A→GRIN2B* cycle.

In the causal structure learning results derived from the Brain dataset, a feedback regulatory circuit consisting of *GRIN2B→DEK→TMSB10→ACVR2A→GRIN2B* was identified. Previous studies have supported several regulatory relationships within this circuit in the nervous system. Specifically, Activin A signalling has been shown to modulate the functional state of the *NMDA* receptor subunit *NR2B/GluN2B* (encoded by *GRIN2B*) via type II receptors, including *ACVR2A*. In cultured neurons, this regulation manifests as reduced phosphorylation of the *NR2B Tyr1472* site, which suggests that the *ACVR2A*–Activin axis may modulate *GRIN2B*-associated signaling outputs[3,4]. Moreover, synaptic *NMDA* receptor–mediated signaling involving the *GRIN2B* subunit has been shown to drive activity-dependent transcriptional programs, and *DEK* has been implicated in regulating such transcriptional responses, providing indirect support for a functional link between *GRIN2B/NMDAR* activity and *DEK*-mediated transcriptional regulation[5,6]. In parallel, *TMSB10* has been reported to influence *TGF-β* superfamily–associated *SMAD2/3* signaling pathways across multiple biological systems, while Activin–*ACVR2A* signaling similarly relies on *SMAD2/3* as a downstream transduction mechanism. This convergence may suggest potential regulatory crosstalk between *TMSB10* and *ACVR2A* within *SMAD*-dependent signaling axes, although direct pairwise regulatory evidence remains limited[7,8]. Collectively, existing literature provides direct functional-level support for the *ACVR2A→GRIN2B* relationship and indirect, pathway- or activity-dependent evidence for the remaining regulatory interactions within this feedback circuit.

#### Supplementary Note 5: SPIDER enables reconstruction of large regulatory networks from sparse perturbation data on the Norman dataset.

We applied a published CRISPRa gene perturbation dataset[66], which is based on the fitness characteristics of K562 cells and was designed to investigate gene interaction effects related to gain-of-function and hematopoietic differentiation. This dataset includes CRISPR knockout perturbations of 105 genes, comprising 99,590 perturbed cells and 11,855 unperturbed control cells, all of which have passed quality control (Supplementary Fig. 12a).

We first constructed a reliable reference 'ground-truth' network under full perturbation coverage, as it achieves high accuracy under dense intervention regimes, just as we reported before. From the original 105 genes, we selected 73 perturbed genes with highly variable expression. Recognizing that subtle changes in certain transcription factors may propagate to substantial downstream effects (inspired by the case of *BACH2*), we further supplemented this set with 20 additional genes, which elicit the largest number of DEGs between perturbed and control conditions (DEGs identified with $p < 0.05$ and $|\log_2 \mathrm{FC}| > 1$). After removing overlapping genes, the union yielded a final set of 78 unique perturbation genes. From this, we inferred a reference causal network comprising 156 edges, serving as the 'ground truth' for subsequent evaluation (Supplementary Fig. 12b).

To simulate sparse perturbations, we designated 20 of these 78 genes as "perturbed" and treated the remaining 58 as unperturbed—mimicking a realistic sparse experimental design. Following SPIDER's pipeline, we first constructed a causal skeleton from the 11,855 unperturbed control samples using conditional independence testing, yielding an initial network of 84 regulatory pairs. Based on this skeleton, we generated six data subsets by identifying first- and second-order neighbors of each perturbed gene and incorporating additional randomly sampled observed genes. From these subsets, SPIDER reconstructed a final causal network that recovered 102 of the 156 ground-truth edges, corresponding to an edge recovery rate of 65.38%(Supplementary Fig. 12b).

Besides, the reconstructed network accurately captured critical feedback cycles, including the TGF-β-mediated regulatory pathway exemplified by *ZC3HAV1*→ *TGFBR2* → *HES7* → *FOXO4* → *ZC3HAV1*(Supplementary Fig. 12b). It is known that *TGF-β* signaling suppresses the function of *KLF1*[67], a key transcription factor in erythrocyte differentiation, and this closed cycle provides a stable regulatory background for the initiation of differentiation-related programs by limiting inhibitory signals. Specifically, *ZC3HAV1*, acting as an RNA-binding factor[68], may regulate the transcriptional homeostasis of *TGFBR2*, the core receptor for *TGF-β*, linking the network to key nodes of *TGF-β* inhibitory signaling[69]; *TGFBR2* transmits signals to the cell nucleus via the *SMAD* cascade, contributing to cell fate determination and differentiation inhibition[70]. The *Notch* downstream *bHLH*-type transcriptional repressor *HES7*, in the context of *TGF-β*/*Notch* cross-regulation, may serve as a node integrating multiple inhibitory signals to influence cellular state transitions and developmental timing[71,72]. Its negative correlation with *FOXO4* suggests a regulatory shift from the signal transduction layer to the transcriptional execution layer[73]. *FOXO4*, a member of the *FOXO* transcription factor family, participates in cell cycle regulation, apoptosis, and stress responses[74]. It can form functional complexes with *TGF-β/SMAD* to regulate genes related to differentiation and growth inhibition. It is predicted that *FOXO4* can regulate *ZC3HAV1*, completing the closed cycle. Although direct experimental validation is lacking, given the transcriptional activity of *FOXO4* and the characteristics of the *ZC3HAV1* promoter[75], this cycle is plausible and provides a verifiable framework for subsequent functional studies. Together, these results underscore SPIDER's ability to scale to moderately large networks under sparse perturbation conditions, accurately recovering core regulatory architecture while maintaining fidelity to known biological pathways.

#### Supplementary Note 6: Further network reconstruction of SPIDER using the Norman dataset.

To focus on genes with significant expression dynamics and potential regulatory significance, we first identified 3,000 highly variable genes. From 11,855 unperturbed cells, we used a Pearson correlation coefficient threshold of $|r| = 0.2$ ($p < 1e - 8$) to select 51 candidate genes that are highly correlated with 105 perturbed genes. By applying SPIDER, we reconstructed a regulatory network comprising 156 nodes and 687 edges (Supplementary Fig. 13a).

We next assessed and compared the functions of core nodes across the networks. We used in-degree and out-degree to quantify node centrality. The high out-degree of the gene *KLF1* (out-degree = 20) is consistent with its role in initiating erythrocyte differentiation (inducing hemoglobin gene expression)[76]. The genes *SPI1* and *ETS2* exhibit relatively balanced in-degree and out-degree values, consistent with their roles as intermediate regulatory nodes in myeloid differentiation and the mitogen-activated protein kinase (*MAPK*) signaling pathway. They integrate upstream stimulatory signals and transmit signals for cell proliferation or differentiation downstream[77,78]. The iron metabolism-related gene *FTL* showed a high in-degree (10), consistent with its role as a downstream effector molecule involved in erythrocyte differentiation[79]. In summary, this confirms that this gene regulatory network aligns closely with cellular physiological processes at the functional level (Supplementary Fig. 13b).

Strikingly, we uncovered a densely interconnected cyclic module encompassing 53 of the 156 genes (33.97%) (Supplementary Fig. 13c). This module exhibited high structural complexity, with multiple overlapping regulatory circuits sharing common edges. Using the nx.simple_cycles(G) function from the NetworkX library, we identified 23082 elementary cycles (each containing $\leq 6$ nodes). Notably, *KLF1* participated in 12822 of these cycles (55.55%), positioning it as the central hub of the entire cyclic module(Supplementary Fig. 13d). All genes within these cycles are functionally linked to established erythrocyte differentiation and growth mechanisms, particularly as key regulators of erythrocyte differentiation, nucleocytoplasmic transport, and iron metabolism (such as *RANBP1*, *RAN*, and *FTL*)[79-81]. This suggests that these circular modules play a coordinated role in cellular differentiation and growth mechanisms. Moreover, genes that determine cell differentiation tend to participate in multiple feedback cycles; consistent with this principle, *KLF1*'s engagement in over half of all detected cycles underscores its potential as a master regulator.

As a concrete example, we highlight a predicted causal circuit: *PTMA* → *RANBP1* → *RAN* → *KLF1* → *STMN1* → *ZC3HAV1* → *PTMA*(Supplementary Fig. 13c), which potentially mediates multilevel regulatory mechanisms during erythrocyte differentiation. Specifically, *PTMA*, a nuclear protein mediating chromatin remodeling and transcriptional regulation[82], may contribute to nucleocytoplasmic transport via *RANBP1*[83], a critical modulator of the Ran GTPase cycle[84]. *RANBP1* may facilitate *RAN* activation[85]. *RAN* may promote nuclear translocation of erythroid lineage-specifying factors, thereby indirectly modulating the master erythroid differentiation transcription factor *KLF1*[76,86]. *KLF1* may contribute to the expression of the cytoskeletal regulator *STMN1*[87], which governs microtubule dynamics during terminal erythroid maturation[88]. *STMN1* may be associated with the *RNA*-binding protein *ZC3HAV1*, which mediates post-transcriptional control and stress responses[68]. Finally, *ZC3HAV1* is predicted to feedback on *PTMA*, which may provide indirect support for a functionally coupled regulatory circuit. Although this circuit has not been fully validated in K562 cells, it is consistent with the established roles of these factors in nuclear transport and erythroid lineage specification, and may provide a testable framework for future functional studies. Together, these results demonstrate that SPIDER is capable of accurately reconstructing core regulatory architectures while maintaining fidelity to known biological pathways.

#### Supplementary Note 7: Literature supporting the reciprocal regulatory relationships within the *BACH2*→*MAFA*→*GAD2*→*INS*→*SAMD11*→*BACH2* cycle.

Each pairwise relationship in this cycle is supported by existing literature: As a key transcription factor associated with the suppression of β-cell function in type 2 diabetes, *BACH2* has been shown to directly inhibit the activity of *MAFA*[9]; *MAFA* has been reported to bind to the *GAD2* promoter and regulate its expression[10]; *GAD2*, essential for *GABA* synthesis, is implicated in the modulation of insulin secretion[11]. *INS* has been reported to regulate *BACH2* through the intermediate *SAMD11*[12], thereby completing the cycle. Collectively, these findings not only provide direct support for some regulatory relationships within this feedback cycle but also offer indirect, pathway-level support for the remaining regulatory interactions, which may indicate potential crosstalk between these pathways.

#### Supplementary Note 8: Literature support for the *CCNA2→HLA-B→NT5E→CD59→CKS1B→CTSB→CCNA2* circuit in the control group.

In the control group, SPIDER identified a feedback regulatory cycle comprising *CCNA2→HLA-B→NT5E→CD59→CKS1B→CTSB→CCNA2*. As a whole, this cycle may be associated with the maintenance of basal homeostasis in the absence of external stimuli. Functionally, *CCNA2* represents a central node in this cycle, which may regulate the fundamental proliferation rhythm during the G1/S and G2/M transitions. This may provide the impetus for cells to maintain normal renewal and metabolic requirements[13,14]. The endogenous protein turnover and metabolic burden generated during cell cycle progression may be integrated into the baseline immune surveillance system via the *HLA-B*-mediated *MHC-I* antigen presentation system, which may enable cells to maintain a dynamic equilibrium between proliferation and self-recognition[15,16].The nucleotide consumption and turnover requirements associated with antigen presentation and metabolic activity may be translated into local metabolic-immune regulatory signals via the adenosine generation process mediated by *NT5E* (*CD73*), which may finely regulating the tension of the extracellular microenvironment without triggering a strong immune response[17,18]. The resulting immunostatic requirements may further activate *CD59*'s inhibitory role on the complement terminal pathway, which may prevent complement-mediated non-specific membrane damage and providing a protective barrier for sustained basal metabolism and cell cycle activity[19,20]. Against this relatively stable immunometabolic backdrop, *CKS1B* may exert a ‘braking’ fine-tuning effect on *CCNA2*-driven cell cycle progression by regulating the ubiquitin-mediated degradation of cell cycle inhibitory factors (such as *p27^Kip1*), which may prevent abnormal proliferation amplification in the absence of stimuli[21,22]. Ultimately, *CTSB*-mediated lysosomal proteolysis and protein turnover may contribute to clear the protein burden accumulated during the aforementioned cycle, immune and metabolic processes, and reset the cellular state back to the cycle regulation level. This completes a closed-cycle regulation from metabolism-immune-cycle to lysosomal homeostasis and back to the cycle starting point[23,24]. Collectively, these findings not only provide direct support for some of the regulatory relationships within this feedback cycle, but also offer indirect, pathway-level support for the remaining regulatory interactions, which may indicate potential crosstalk between these pathways.

#### Supplementary Note 9: Literature support for the *EIF4A1→NOLC1→SINHCAF→CKS1B→HMGB1→H2AFZF→EIF4A1* circuit in the IFN-γ group.

In the IFN-treated group, SPIDER identified a stress-regulatory cycle comprising *EIF4A1→ NOLC1→SINHCAF→CKS1B→HMGB1→H2AFZ→EIF4A1*, which may reflect an adaptive closed-cycle mechanism associated with chromatin homeostasis under IFNγ stimulation. Specifically, *EIF4A1*, a key *RNA* helicase in the translation initiation complex, which reshapes the cell's protein synthesis profile under IFNγ stimulation by selectively regulating mRNA translation. This may prioritize translation resources for stress and repressive programmes[25,26]. Changes in translational output may subsequently impose new demands on ribosome biogenesis and nucleolar function, which may transmit signals to *NOLC1*, prompting it to mediate adaptive remodelling of nucleolar structure and rRNA synthesis[27,28]. Changes in the nucleolus-transcription system may further direct *SINHCAF* (*FAM60A*) to participate in chromatin deacetylation and transcriptional repression, which may be linked to the *SIN3A-HDAC* co-repressor complex, thereby embedding stress signals into the gene expression regulatory framework[29,30]. As the transcriptional programme adjusts, cell cycle control may be synchronously integrated into the stress response framework; *CKS1B* may restrict proliferation by influencing the stability of cyclin-inhibitory factors, ensuring that energy and resources are directed towards stress adaptation rather than cell division[22,31]. Under conditions of restricted proliferation and high stress, *HMGB1*, a chromatin-binding protein, may participate in the regulation of *DNA* conformation and transcriptional plasticity. It may also function as a damage-associated molecular pattern (*DAMP*) under stress conditions, which may amplify cellular response signals[32,33]. Ultimately, *H2AFZ* (*H2A.Z*) may provide a structural buffer for transcriptional stability under stress conditions by regulating chromatin accessibility and nucleosome dynamics. It conversely influences the set of genes that can be efficiently translated, relaying stress-chromatin regulatory signals back to the translation level dominated by *EIF4A1*, thereby completing the stress-homeostasis feedback cycle[34,35]. Collectively, these findings not only provide direct support for some of the regulatory relationships within this feedback cycle, but also offer indirect, pathway-level support for the remaining regulatory interactions, which may indicate potential crosstalk between these pathways.

#### Supplementary Note 10: Literature support for the *PRSS3→STAT1→CDKN2B→SNRPE→HLA-A→TIMP1→PRSS3* circuit in the co-culture group.

In co-culture conditions, SPIDER identified a feedback regulatory cycle comprising *PRSS3→STAT1→CDKN2B→SNRPE→HLA-A→TIMP1→PRSS3*, which may represent a dynamic adaptive mechanism of tumour cells under immune pressure. This cycle is associated with *PRSS3*, a member of the serine protease family, which has been shown to alter the physical and signalling characteristics of the tumour-immune interface by influencing the hydrolysis of extracellular matrix proteins and the structure of the local microenvironment. This may provide indirect support for the activation of downstream immune recognition pathways[36,37]. This change is consistent with the *STAT1*-mediated *IFN-JAK-STAT* signalling axis, which has been reported to drive the initiation of transcriptional programmes for immune response-related genes and may serve as a central molecular hub for T-cell-mediated antitumour responses[38,39]. Sustained activation of immune signalling is linked to an inhibitory requirement on cell proliferation; consequently, *CDKN2B* (*p15^INK4b*) has been shown to be upregulated, limiting the G1→S transition by blocking *CDK4/6* activity. This may promote a state more conducive to immune interactions rather than rapid division[40,41]. To effectively translate these transcriptional changes into functional outputs, *SNRPE* may contribute to the regulation of the maturation and processing of immune- and cell cycle-related transcripts as a core component of the spliceosome, which may ensure the accurate expression of immune signals[42]. Mature immune-related transcripts are consistent with enhanced antigen presentation mediated by *HLA-A*, which may increase the recognisability of tumour cells to $CD8^+$ T cells[15,43]. The resulting immune stress suggests that *TIMP1* may mitigate the intensity of immune attacks by altering matrix tension and tissue structure through its involvement in extracellular matrix remodeling and the regulation of *MMP* activity, while simultaneously modulating proteolytic-related signaling. This reconnects the regulatory cycle to *PRSS3*, forming a feedback system in which immune recognition and structural adaptation may counterbalance one another[44,45]. Collectively, these findings not only provide direct support for some of the regulatory relationships within this feedback cycle, but also offer indirect, pathway-level support for the remaining regulatory interactions, which may indicate potential crosstalk between these pathways.

#### Supplementary Note 11: hESCs Perturb-seq data preprocessing

To uncover more gene-regulation relationships, we grouped the data by perturbation label (target_gene) following quality control, excluding 5,516 genes with low variability (variation range $\leq 0.127$) and retaining 12,564 genes. We then calculated the Pearson correlation between each disrupted gene and the observed genes across 38,176 control cells. After screening for significantly correlated genes for each disrupted gene using a threshold of a correlation coefficient of 0.3 ($p < 1 \times 10^{-10}$), we took the union of these genes with the disrupted genes to obtain 7,319 genes. Among these, the number of genes with a correlation coefficient greater than 0.3 for the five disrupted genes '*KAT2A*', '*MAU2*', '*SSBP1*', '*STAT6*', and '*TAZ*' had zero genes with correlation coefficients greater than 0.3; these were therefore excluded to reduce the impact of noise, leaving 145 perturbed genes. In the preliminary correlation analysis, we found that the majority of perturbation genes had a large number of significantly correlated observed genes, reaching into the thousands; for example, *AKT2* had 4,905 genes with correlation coefficients greater than 0.3. Given that network density and node scale increase the computational burden and reduce the accuracy of conditional independence calculations, we did not use skeleton information for data partitioning, but instead employed random sampling. Each data subset is treated as a local causal reconstruction unit and fed into the recurrent causal ensemble algorithm. For weight thresholding, the median weight of each subset is used as the threshold. Finally, directional conflicts are resolved via a voting mechanism, and the results are integrated into a complete causal network.

#### Supplementary Note 12: Literature supporting the reciprocal regulatory relationships within the *AKT2→TSCL→mTORC1→S6K1→AKT2* cycle

In our causal structural learning analysis of a dataset based on hESCs, SPIDER identified a key metabolic feedback regulatory circuit centered on *AKT2*: *AKT2→TSC2→mTORC1→S6K1→AKT2*. Numerous previous studies have reported the central regulatory role of this cascade in pluripotent stem cells and other mammalian systems[46,47]. Specifically, *AKT2* has been shown to directly phosphorylate *TSC2* at key inhibitory residues, thereby releasing inhibition of the small GTPase Rheb, and may be linked to *mTORC1*[48]. Activated *mTORC1* may be linked to the phosphorylation of its downstream effector *S6K1*, which may contribute to driving robust protein synthesis and anabolic processes required for stem cells to maintain pluripotency and self-renewal[49]. Notably, our model is consistent with the homeostatic regulatory mechanisms inherent in this pathway: activated *S6K1* may mediate negative feedback inhibition upstream of *PI3K-AKT* signaling by phosphorylating and destabilizing insulin-like growth factor-1 (*IRS1*), thereby attenuating *PI3K* activation and limiting excessive phosphorylation of *AKT2*[50,51]. This inhibitory feedback of *S6K1* on *AKT2* may establish a steady-state autonomous regulatory cycle that may finely regulate the amplitude and duration of *AKT2-mTORC1* signaling in hESCs. Collectively, these findings provide support for the notion that feedforward activation from *AKT2* to *S6K1* and negative feedback inhibition from *S6K1* to *AKT2* together constitute a functionally coordinated metabolic homeostasis network.

#### Supplementary Note 13: Literature supporting the reciprocal regulatory relationships within the *AKT2→P21→CDK2→E2F1→AKT2* cycle

In the causal structure learning results derived from the H1 hESCs dataset, SPIDER identified a cell-cycle-associated feedback cycle comprising *AKT2 → P21 → CDK2 → E2F1 → AKT2*. Previous investigations have shown the regulatory connections within this pathway in the context of stem cell proliferation and pluripotency maintenance. *AKT2* may contribute to the phosphorylation and inhibition of the cyclin-dependent kinase inhibitor *P21*[52], relieving its suppression of *CDK2* activity; active *CDK2* then promotes Rb phosphorylation and the release of transcription factor *E2F1* to drive G1/S progression and cell cycle entry[53]. Importantly, *E2F1* has been shown to transcriptionally regulate multiple components of the *PI3K–AKT* axis, including direct or indirect upregulation of *PDK1* and *PI3K* subunits, which may enhance the phosphorylation and activation of *AKT2*[54]. This *E2F1*-mediated positive reinforcement of *AKT2* expression and activity may establish a feedforward-feedback cycle that sustains proliferative signaling in human embryonic stem cells. Collectively, these findings provide support for both the forward regulatory cascade and the retrograde control of *E2F1* on *AKT2* within this circuit.

#### Supplementary Note 14: Literature supporting the reciprocal regulatory relationships within the *AKT2→YAP→TEAD→CTGF→AKT2* cycle

In the causal structure learning results derived from the H1 hESC dataset, SPIDER identified a mechanosensitive and cell-fate-related feedback cycle comprising *AKT2→YAP→TEAD→CTGF→AKT2*. Existing studies have shown the regulatory interactions within this pathway in human pluripotent stem cell models. *AKT2* may contribute to the phosphorylation of *YAP* at Ser127, promoting its cytoplasmic retention and limiting its nuclear association with *TEAD* transcription factors[55], thereby reducing expression of target genes including *CTGF*[56]. Conversely, *CTGF*, as a secreted matricellular factor, may be associated with modulation of cell surface integrin and growth factor receptor signaling, which in turn may engage *PI3K–PDK1* signaling to promote *AKT2* phosphorylation and activation[57]. In addition, *YAP–TEAD* complexes have been reported to directly or indirectly enhance the transcription of upstream regulators of *AKT*[58], further reinforcing *AKT2* activity in a positive feedback manner. Such crosstalk may indicate potential modulation of *AKT2* signaling by the *YAP−TEAD−CTGF* module, balancing stem cell self-renewal and mechanosensitive lineage commitment. Collectively, these findings provide support for both the forward regulation from *AKT2* to *CTGF* and the retrograde regulatory input from *CTGF/YAP* signaling back to *AKT2*, forming a closed functional circuit.

### Supplementary Figures

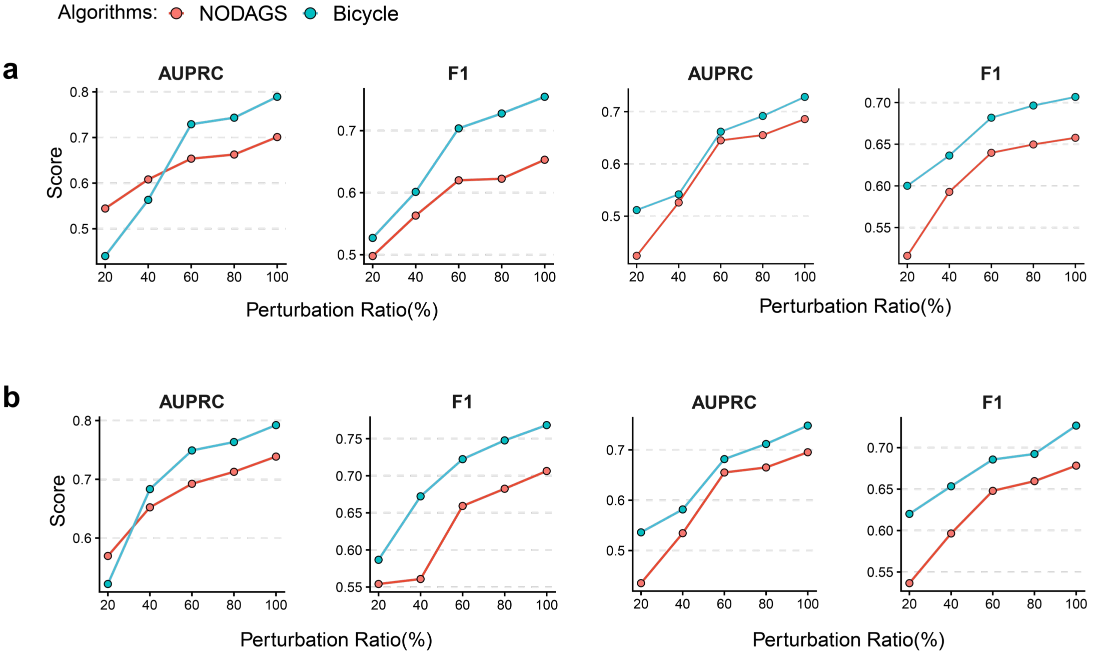


**Supplementary Fig. 1 | The performance of the cyclic causal algorithm under different perturbation ratios**. **a**, The results of a performance comparison between Bicycle and NODAGS algorithms conducted under nonlinear scenarios with 50 and 100 nodes, in terms of average AUPRC and F1 scores across different intervention ratios. **b**, The results of a performance comparison between Bicycle and NODAGS algorithms conducted under linear scenarios with 50 and 100 nodes, in terms of average AUPRC and F1 scores across different intervention ratios. For all the performance metrics presented, the values are shown as the average of five experimental results.

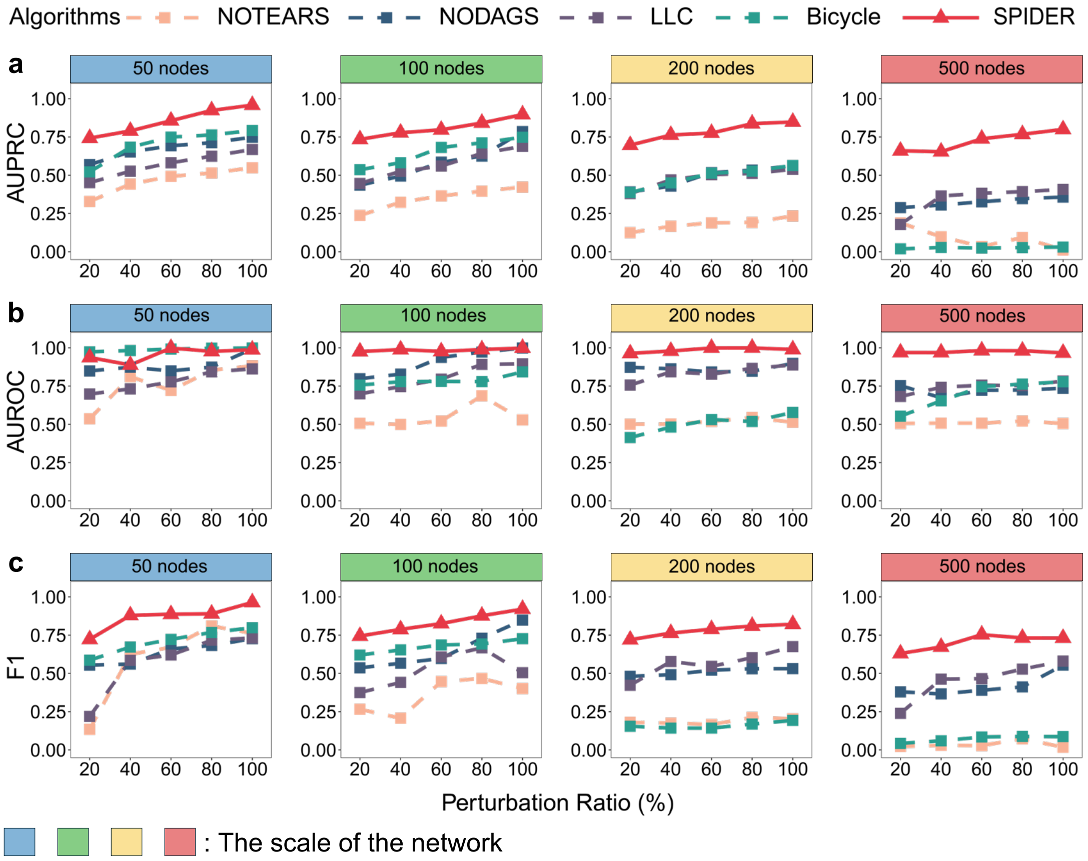


**Supplementary Fig. 2 | The performance of SPIDER and the baseline algorithms on synthetic datasets defined by a linear function.** **a**, The average AUPRC performance of different algorithms across different data scales. **b**, The average AUROC performance of different algorithms across different data scales. **c**, The average F1 score performance of different algorithms across different data scales. For all line charts, the data is represented as averages.

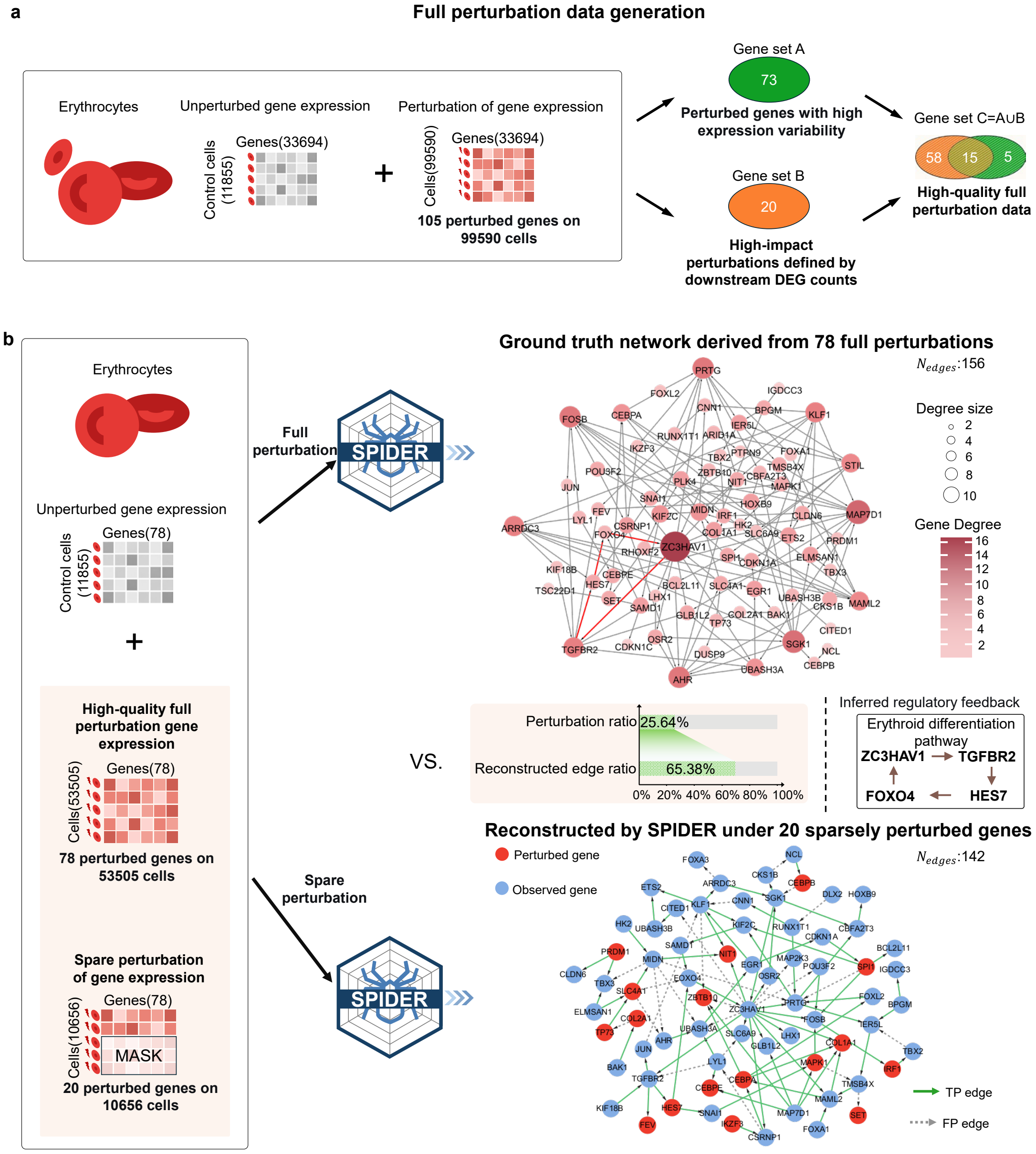


**Supplementary Fig. 3 | Validation of SPIDER's scalability on the Norman dataset for causal network reconstruction under sparse perturbation. a,** Schematic workflow to generate high-quality full perturbation benchmark data from erythrocytes. **b,** Ground-truth network reconstructed by SPIDER from 78 full perturbations. The lower panel shows the network reconstructed from only 20 perturbed genes; edges consistent with the ground-truth network are highlighted, and the box outlines the erythroid differentiation regulatory pathway.

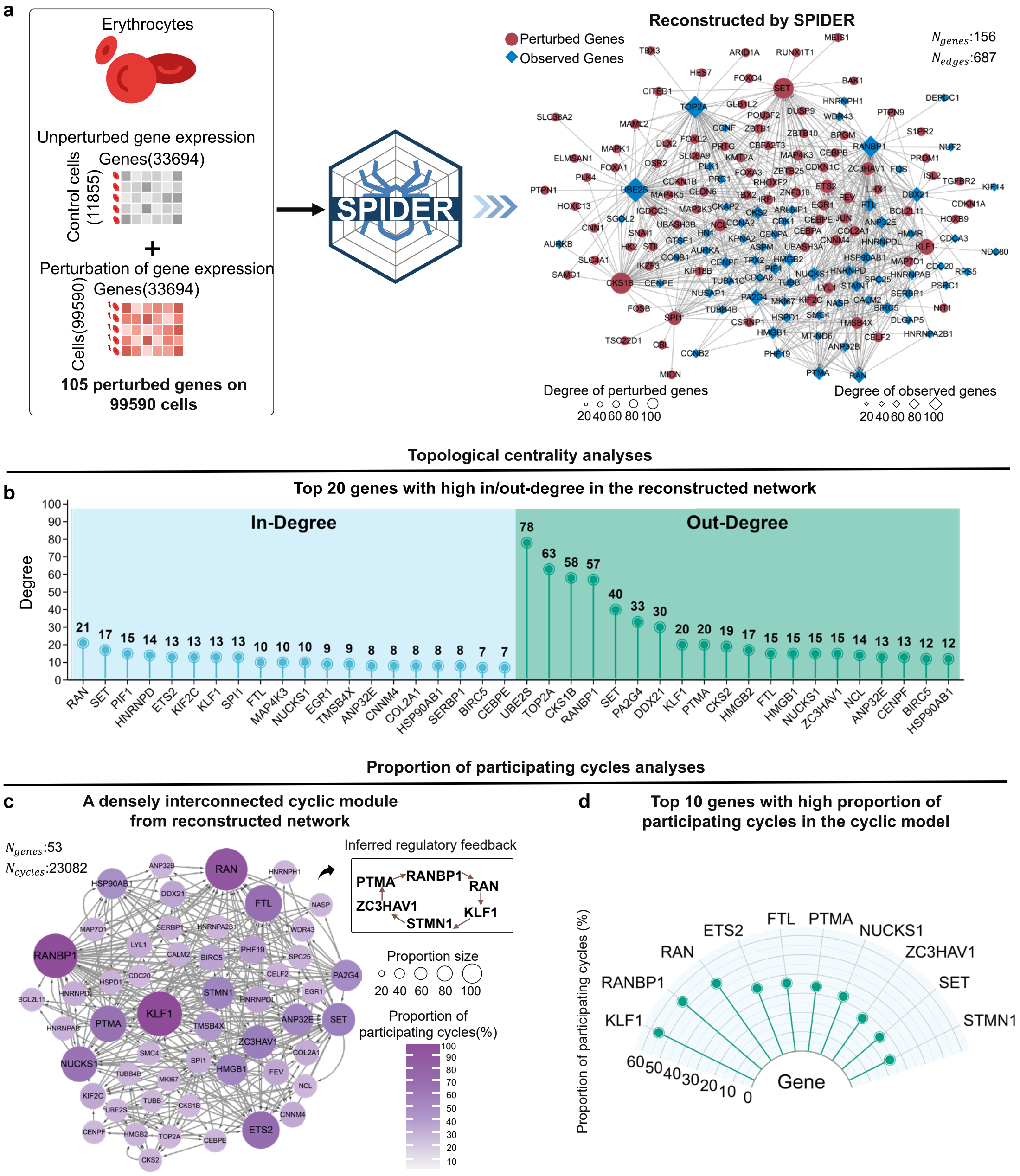


**Supplementary Fig. 4 | Extended causal-network analysis using expanded gene sets on the Norman dataset. a,** A network reconstructed by expanding the 105 perturbation genes from the raw data. **Topological centrality analyses**: **b,** The top 20 genes in the reconstructed network from (a), sorted by out-degree/in-degree. **Proportion of participating cycles analyses: c,** A cyclic module from the reconstructed network in (a), with a box highlighting an erythrocyte differentiation pathway. **d,** The top 10 genes in (c), sorted by the proportion of participating cycles, identifying key feedback regulators (*KLF1*, *RANBP1*).

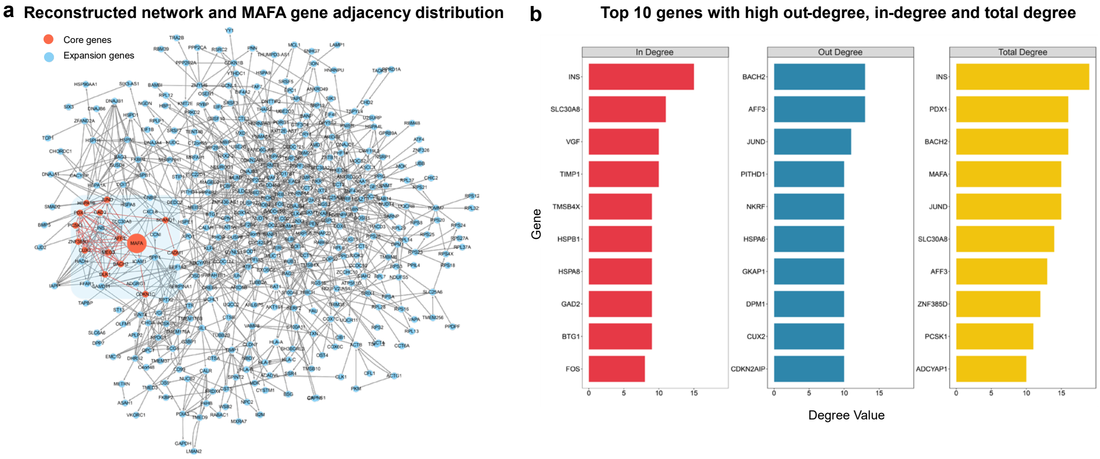


**Supplementary Fig. 5 | Network analysis of an expanded Perturb-seq dataset from pancreatic islet cells in T2D**. **a**, The resulting network, in which the purple nodes represent genes targeted for analysis. **b**, The top 10 genes with high out-degree, in-degree, and total degree in the network.

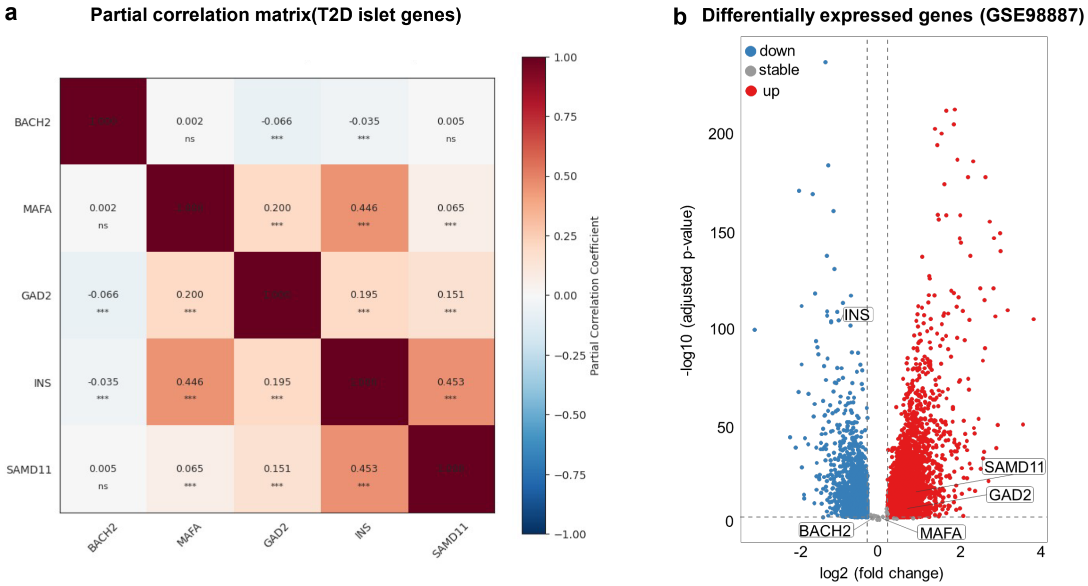


**Supplementary Fig. 6 | Validation of the *BACH2→MAFA→GAD2→INS→SAMD11→BACH2* feedback circuit in human islet scRNA-seq data (GSE98887)**. **a,** The heatmap displays the partial correlation coefficients of *BACH2*, *MAFA*, *GAD2*, *INS*, and *SAMD11* after controlling for the effects of the remaining genes, reflecting the net linear relationships among the genes. Red and blue represent positive and negative correlations, respectively; *** indicates $p < 0.001$. **b,** Wilcoxon rank-sum analysis identified significant expression changes in *GAD2*, *SAMD11* and *INS* in T2D relative to controls, whereas *BACH2* and *MAFA* exhibited no transcriptional differences. The findings support hierarchical transcriptional regulation with invariant master regulators and remodeled downstream genes.

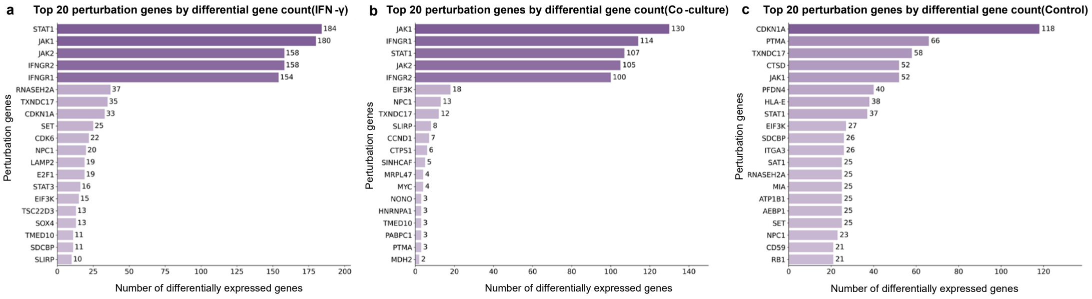


**Supplementary Fig. 7 | The analysis of DEGs between the perturbed group and the unperturbed group under each condition**. **a,** In the IFN group, DEGs were highly concentrated in the *IFN-γ–JAK/STAT* pathway (*STAT1, JAK1*, *JAK2*, *IFNGR2*, *IFNGR1*, all with gene_count > 150). Genes in this pathway correlate with melanoma immune checkpoint inhibitor response and resistanc[59]. **b,** Co-culture samples harboured fewer *JAK/STAT*-related DEGs (gene count 100-130). Transcriptional changes involved antigen presentation and immune evasion, revealing more complex tumour-immune transcriptional feature[60]. **c,** Control DEGs centred on *CDKN1A* and *PTMA*, governing cell cycle and metabolism. Basal tumour transcription prioritises cellular homeostasis with minimal immune pathway activation in the absence of immune stimulatio[61]. All datasets were normalised and analysed with the Wilcoxon rank-sum test. DEGs were screened by thresholds of $p < 0.05$ and $|\log_2 FC| > 1$. Genomes were ranked by total DEG counts, and the top 20 genomes are displayed.

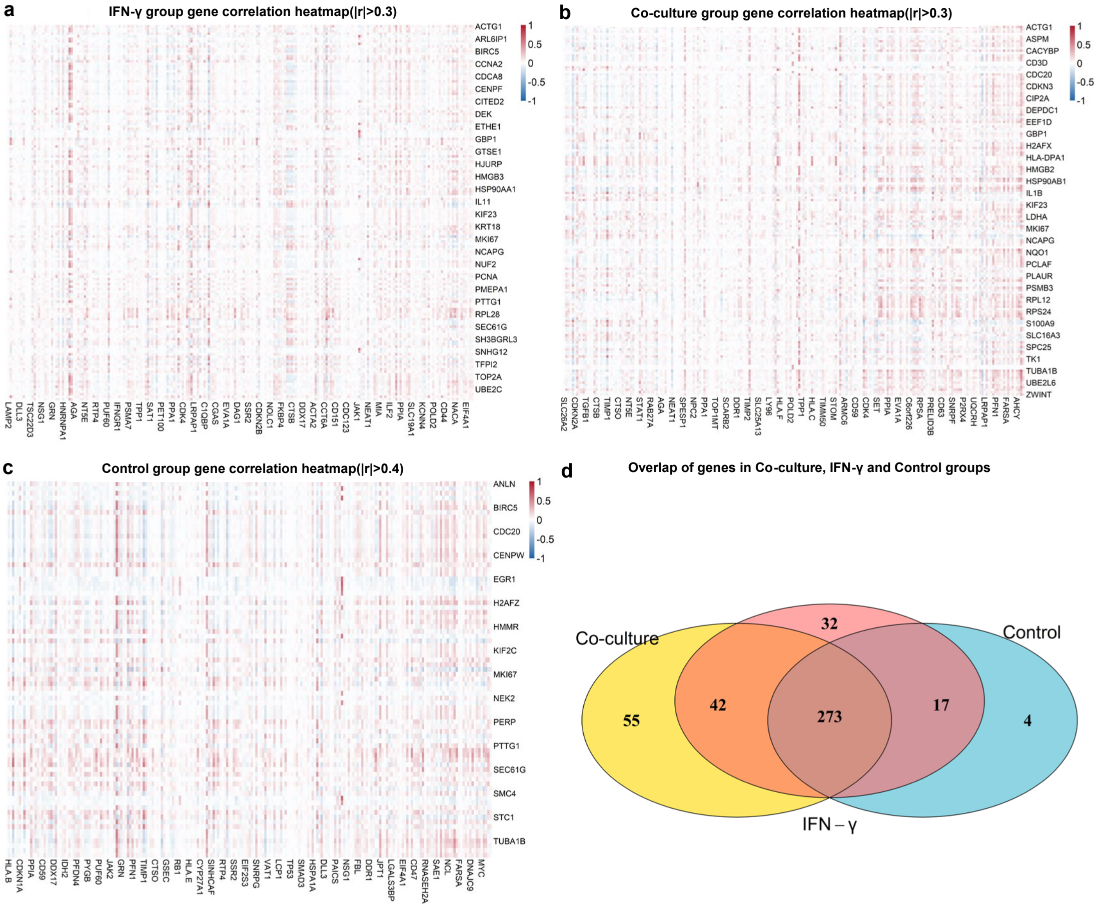


**Supplementary Fig. 8 | Shared gene identification across three experimental conditions.** **a,** 10,288 unperturbed IFN group samples: significantly correlated genes ($r=0.3$) combined with perturbed genes yielded 364 genes. **b,** 7,556 unperturbed co-culture group samples: significantly correlated genes ($r=0.3$) combined with perturbed genes yielded 370 genes. **c,** 4,963 unperturbed control group samples: significantly correlated genes ($r=0.4$) combined with perturbed genes yielded 294 genes. **d,** The intersection of the three groups' gene unions gave 273 common genes. After quality control, Pearson correlations between perturbed genes and 3,000 highly variable genes in each unperturbed group were calculated. Common genes were used to construct causal skeletons via conditional independence in unperturbed groups under different conditions. Each group was split into 16 subsets; edge retention ratios (IFN: 0.0261, co-culture: 0.0256, control: 0.0331) served as subset thresholds, with results integrated into a complete gene causal regulatory network.

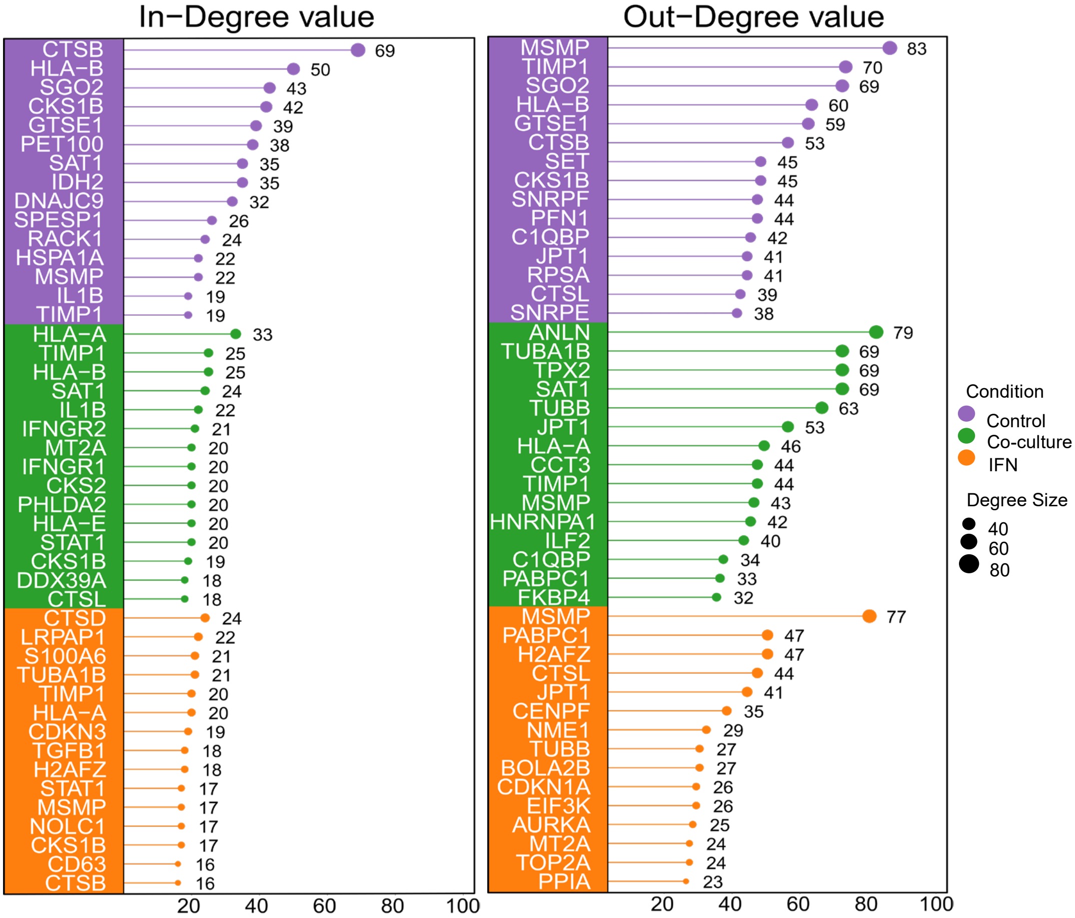


**Supplementary Fig. 9 | In-degree and out-degree distributions of genes in regulatory networks under three experimental conditions**. The horizontal axis indicates degree values; dot size corresponds to the magnitude of the degree, and genes are arranged in descending order of the matched degree within each group.

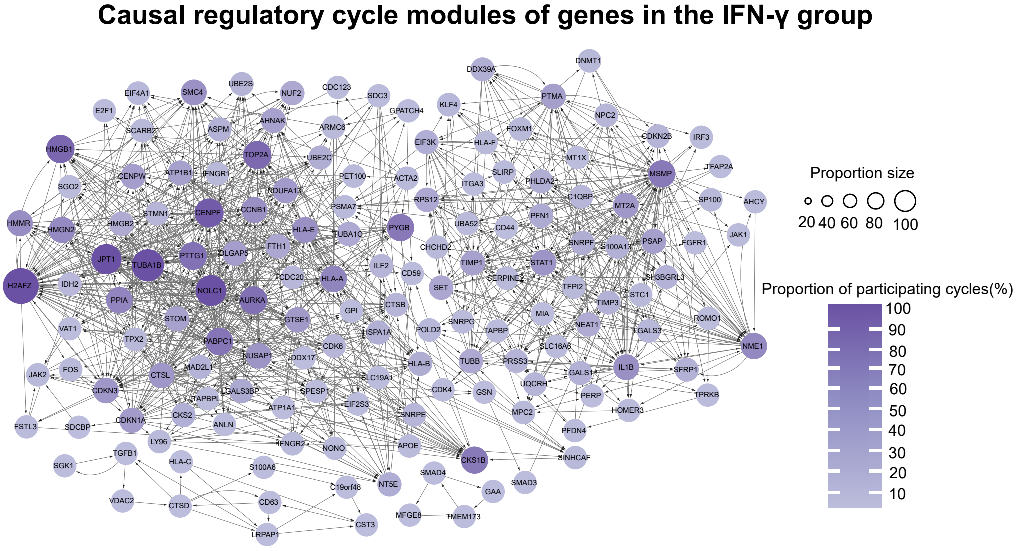


**Supplementary Fig. 10 | Cyclic modular network in the gene causal network of the IFN-γ group.**

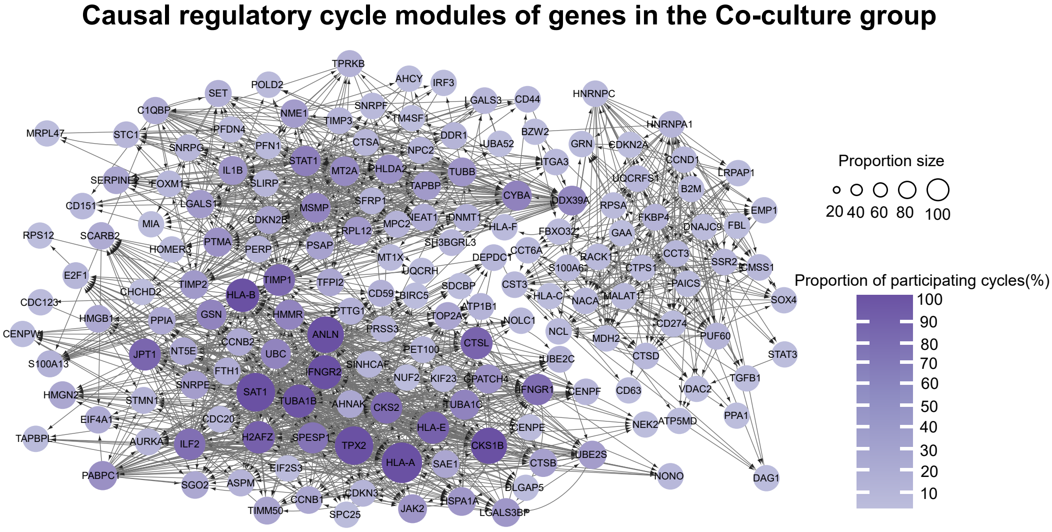


**Supplementary Fig. 11 | Cyclic modular network in the gene causal network of the co-culture group**.

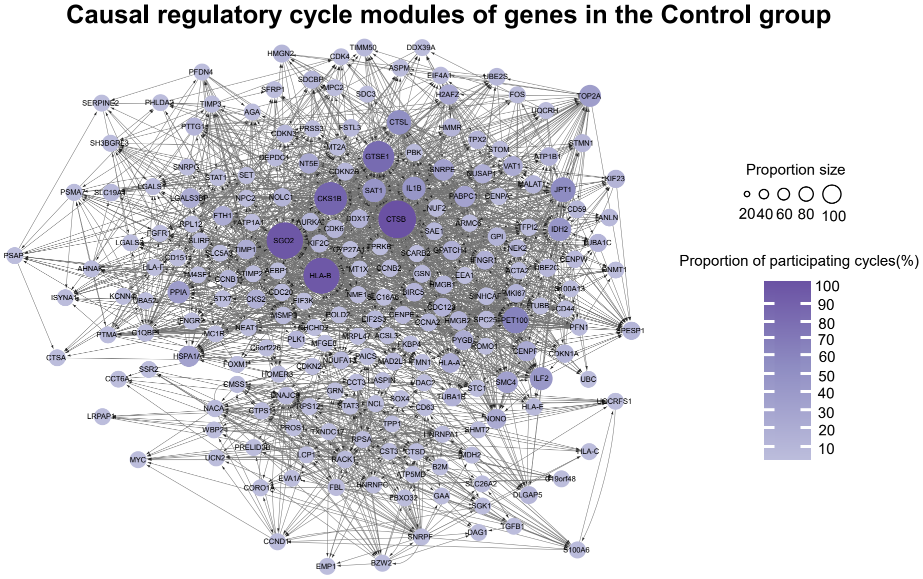


**Supplementary Fig. 12 | Cyclic modular network in the gene causal network of the Control group.**

Supplementary Figs. 10-12. Circular modules retrieved from gene regulatory networks across three experimental conditions. **In the IFN group**, *H2AFZ* occupied 42.77% of the circular module and functioned with *NOLC1* and *HMGB1* to construct a chromatin regulation-stress homeostasis cycle. *H2AFZ* facilitates chromatin accessibility and persistent stress gene expression following IFN-γ treatment[62]. *HLA-A* was the dominant hub accounting for 31.71% **in the Co-culture group**; *HLA-B*, *HLA-E*, *ANLN* and *TPX2* formed an immune recognition–structural adaptation module, supporting bidirectional crosstalk between antigen presentation and tumour structural remodelling during tumour–immune communication[63-65]. **The Control group** was mainly composed of *CTSB* (44.62%), *SGO2* and *HLA-B*. These genes control basal metabolism and cell division with limited immune functions, leading to scattered network organisation without external stimulation[61]. The three networks displayed specialised functions of basal homeostasis, stress regulation and immune interaction. The matching between module composition and gene biological functions verified network architecture validity and computational inference reliability.

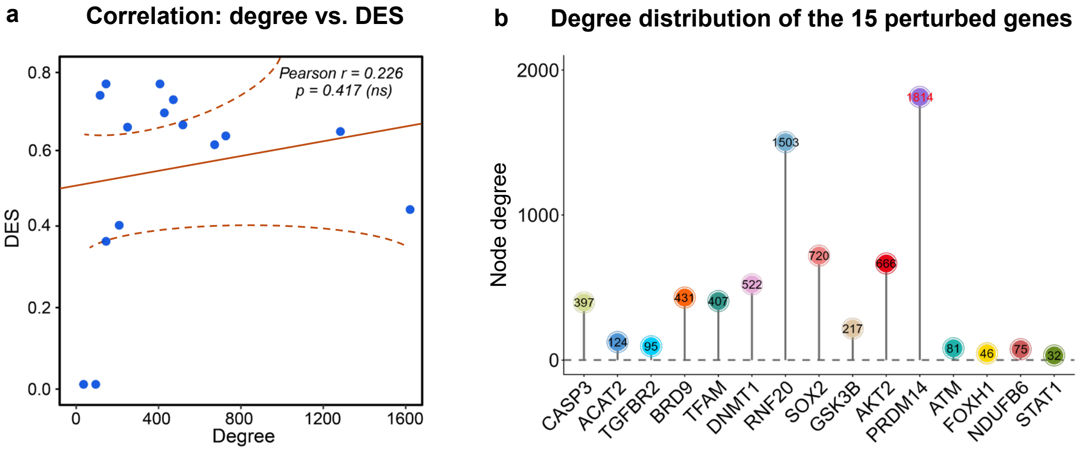


**Supplementary Fig. 13 | Analysis of the correlation between the degree distribution of perturbation genes and DES. a,** Correlation between node degree in the global causal network and DES for 15 unseen perturbed genes. Pearson correlation analysis reveals no significant linear association ($r=0.226$, $p=0.417$), demonstrating that prediction performance is independent of network connectivity. **b,** Node degree distribution of the 15 perturbed genes, spanning a wide range from 32 (*STAT1*) to 1814 (*PRDM14*), demonstrating representative coverage of high- and low-connectivity nodes in the network.
